# A neuromodulated mixture-of-experts model learns reusable strategies for flexible decision making

**DOI:** 10.64898/2026.12.14.773937

**Authors:** Sounak Mohanta, Kanha Batra, Anousheh Bakhti-Suroosh, Clara N. Yi, May G. Chan, Ruby Tseng, Kelbi Banducci, Jiaqi Zhang, Sophie E. Poelmann, Christopher R. Lee, Tanisha Roy, Kelly Chang, Tristan B. Tuazon, Romy Wichmann, Caroline Jia, Ben Tsuda, Bryan Nielsen, Laurel R. Keyes, Yulong Li, Talmo Pereira, Terrence J. Sejnowski, Kay M. Tye

## Abstract

As food and predators change with the seasons, animals must decide whether to keep a familiar strategy or switch. In the prefrontal cortex (PFC), neuromodulators such as dopamine regulate these decisions. Whether neuromodulation teaches new strategies or reweights existing ones is unclear. In a Neuromodulated Mixture-of-Experts model (NeMoE), a supervisor’s neuromodulator-like signals weight experts, each standing for a neural circuit that learns its own strategy. In a seasonal foraging assay, mice and NeMoE stayed longer at a reward port for large rewards, regardless of shock rate, whereas a recurrent network without neuromodulation always stayed there. NeMoE’s experts kept their strategies across seasons while its neuromodulators changed how much each was used. In the medial PFC, activity separated seasons mainly by reward size, like NeMoE’s supervisor but not its experts, and dopamine adapted after switches to larger reward, like NeMoE’s prediction error. Neuromodulation may thus adapt behavior by reweighting existing strategies.

---

Foraging animals must decide how much effort and risk a resource is worth, and the answer changes with resource availability and predatory threat^1,2^. In the wild, both shift with the seasons, so animals must repeatedly choose whether to keep a familiar strategy or switch to another. Many animals produce offspring multiple times a year, so the season of birth also sets the order of experience. An animal born in summer first sees an abundant season and then a harsh one, and one born in winter sees the opposite. In laboratory experiments, the order of experience changes how well animals learn^3^ and which strategies they end up using^4^. Switching between strategies relies on the prefrontal cortex (PFC)^5,6^. In rodents, prefrontal areas contribute to foraging decisions that depend on a hidden state^7^, and the medial PFC (mPFC) encodes aversive stimuli^8^ and, with its amygdala inputs, guides behavior when cues for reward and punishment conflict^9^.

PFC populations combine context with stimuli and choices^10^, and different contexts can be coded along separate axes of the same population^11,12^. Neuromodulators can reconfigure the same anatomical circuit to produce different outputs^13,14^. In the PFC, dopamine inputs determine whether mice keep or abandon a learned strategy^15^ and sharpen how mPFC neurons encode aversive stimuli^8^. Removing noradrenergic inputs impairs shifting attention between stimulus dimensions^16^, and depleting serotonin makes animals stick with a previously rewarded stimulus after a reversal^17^.

How neuromodulators produce these effects is less clear. Theories have assigned them roles in setting learning parameters^18^, signaling uncertainty^19^, stabilizing or destabilizing cortical activity^20^ and reporting the average reward rate that sets the vigor of responding^21^. More broadly, two roles have been proposed for a neuromodulatory signal^22^. It could act as a teaching signal that gates changes in synaptic weights, as reward prediction errors do^23^ and as acetylcholine and the monoamines do for spike-timing-dependent plasticity^24^. In three-factor learning rules, a third, neuromodulatory signal decides whether coincident pre- and postsynaptic activity changes a synapse^25^. Alternatively, a neuromodulator could act as a control signal that changes what the circuit does with its existing weights, for example by changing the gain and excitability of neurons^13,26^, as proposed for noradrenaline, which may shift behavior between exploiting the current option and exploring alternatives^27^. A control signal can switch between behaviors that the circuit already has, and it can do so faster than synaptic learning, because nothing has to be relearned. When familiar conditions return, animals reuse behaviors they learned earlier^28,29^, which a control signal could support.

Recurrent networks trained on many tasks reuse the same representations and dynamics across related tasks^30,31^, and when trained by reinforcement learning can infer the context from recent actions and outcomes, which has been proposed as a model of how the PFC itself adapts^32,33^. Other models switch between contexts with a gating network that selects among expert networks^34,35^, and one such model of the PFC, DynaMoE, adds a new expert whenever a new task requires one^35^. Neuromodulation has also been built into artificial networks in both roles^36^, as a learned signal that gates changes in weights^37^ and as a control signal that modulates the gain of existing weights^38,39^ or activations^40–43^. In these control models, a low-dimensional signal can switch a network between distinct behaviors. The signal for each behavior was assigned by the experimenter^38,42^, learned to reproduce experimenter-defined target outputs^39,40^ or learned by reinforcement^41^. Most of these models were developed in tasks in which context determines which response is correct, and networks were often trained toward supervised targets. In natural settings, no response is correct, and context changes how rewarding and how risky the same actions are. Neuromodulation is a natural candidate for weighing reward against threat, but whether it does so by teaching new strategies or by reweighting existing ones remains unknown.

Using a free-choice seasonal foraging assay, mPFC calcium imaging and dopamine photometry, and a Neuromodulated Mixture-of-Experts model (NeMoE), we tested the hypothesis that the PFC tracks recent reward and shock and, through neuromodulation, reweights behavioral strategies that do not themselves depend on context. In the assay, four light-cued ’seasons’ crossed reward size with the rate of footshock. After learning that a tone signaled reward, mice could on every trial wait at home (a platform safe from shock), explore the arena or approach the reward port. As a laboratory analogue of birth in different seasons, mice followed one of two curriculums, which began with either a large-reward, low-shock season (summer-starting) or a small-reward, high-shock season (winter-starting), and we trained NeMoE on each. Building on DynaMoE^35^, NeMoE uses a supervisor network that releases neuromodulators to weight the policies of a fixed set of expert networks. We treat these neuromodulators as abstract signals that stand for the neuromodulatory state of the prefrontal circuit as a whole, not as any one transmitter or source nucleus. Each expert stands for a neural circuit that learns its own strategy, and no strategy is set in advance. Mice spent more time at the port in the large-reward seasons, regardless of shock rate, and NeMoE learned the same preference, whereas a long short-term memory network (LSTM) without neuromodulation, trained on the same curriculums, stayed at the port in every season. Each NeMoE expert behaved similarly in every season, and the neuromodulators shifted how much each contributed to behavior. The mPFC population separated the seasons by reward size, as NeMoE’s supervisor network did, and mPFC dopamine was higher in the large-reward seasons and adapted like a prediction error after switches to larger reward. These findings suggest that neuromodulation can adapt foraging strategies to changing seasons by reweighting existing ones, and that mPFC activity and dopamine carry the reward-size signal that such reweighting would need.

## RESULTS

### NeMoE learns mouse-like seasonal foraging

We first investigated how mice adapt their foraging to changes in reward and threat. Mice foraged in an assay in which four light-cued ’seasons’ crossed reward size with shock rate (Fig. 1a). On each trial, a tone signaled that a liquid reward was available at the port until it was removed 20 s later, while shocks were delivered through the grid floor at random intervals. Spring offered a small reward and no shocks, Summer a large reward and few shocks, Fall a large reward and frequent shocks, and Winter a small reward and frequent shocks. Summer and Fall shared the large reward, Spring and Winter the small reward, and Fall and Winter the high shock rate. On every trial, mice were free to wait at home, explore the arena or approach the port, and no response was instructed. After reward-only (Spring) sessions and shock titration (Methods), 22 mice followed one of two curriculums of 47 blocks of 10–60 trials over 14 sessions. Thirteen followed a summer-starting curriculum, in which alternating blocks of Spring and Summer were joined first by Winter and then by Fall (summer-starting mice; Fig. 1a), and the other nine followed a winter-starting curriculum, which began with Winter in place of Summer (winter-starting mice; Fig. 1a). Starting in a rich, safe season or in a lean, dangerous one gives the mice different early experience, which can bias what animals do later^4,44^, so we trained NeMoE on each curriculum and compared it with the mice on their own curriculum.

**Figure 1.**
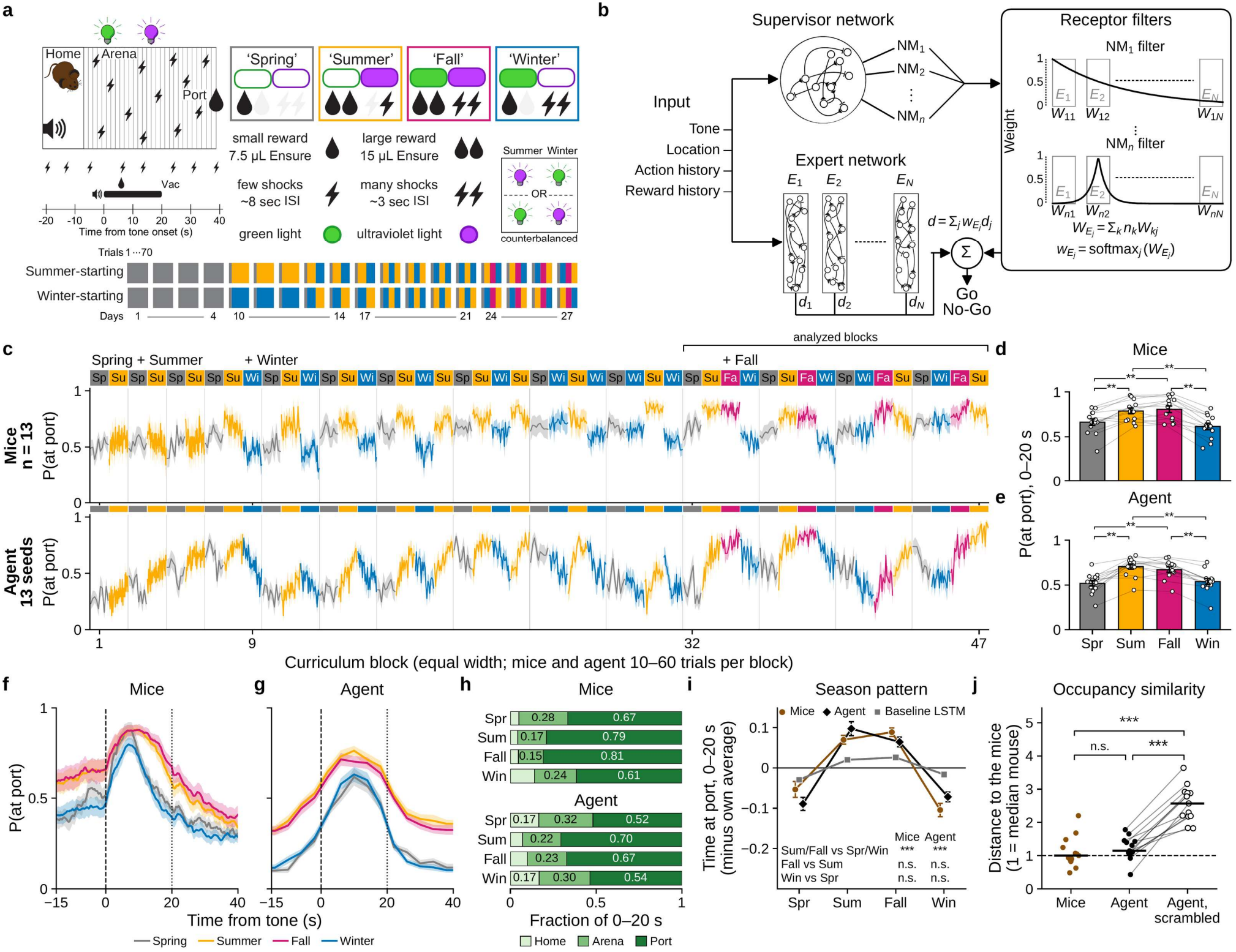
NeMoE, a neuromodulated mixture-of-experts, learns mouse-like behavior in a seasonal foraging assay. Summer-starting mice (*n* = 13) and NeMoE (’Agent’; 13 seeds) on the same 47-block curriculum (10–60 trials per block). Panels **d**–**j**, analyzed blocks 32–47. **a**, Assay: four light-cued seasons (lights only for mice) cross reward size with shock rate; a tone (0–20 s) signals reward at the port until vacuum removal (Vac). Bottom, the two curriculums. ISI, inter-shock interval. **b**, NeMoE. Inputs (tone, location, last action and last reinforcement; no season input) reach the supervisor network, one long short-term memory network (LSTM) of 30 units, and the expert network, LSTMs of 10 units each (E_1_…E_N_, the experts; the numbers of experts (here 3) and NMs (here 4) are free parameters, chosen by a parameter search (Extended Data Fig. 1)). The supervisor LSTM releases four neuromodulators (NMs; NM_1_ is also trained to predict the net outcome, Methods). Receptor filters W_kj_ turn the NMs into expert weights w_Ej_ = softmax_j_(Σ_k_ n_k_W_kj_), which mix the experts’ decisions (d = Σ_j_ w_Ej_d_j_). **c**, P(at port) in the 0–20-s reward window across the summer-starting curriculum; thin lines, session boundaries; blocks drawn at equal width. **d**,**e**, P(at port) per season, mice (**d**) and NeMoE (**e**). Bars, means; circles, individuals. Two-sided exact Wilcoxon signed-rank tests, Holm-corrected over six pairs; unmarked pairs, *P* ≥ 0.05. **f**,**g**, P(at port) around the tone (NeMoE, one 4-s bin per model time step; the agent receives the time within the trial, so it can move to the port before the tone; Methods). Dashed line, tone; dotted line, end of reward. **h**, Fraction of the reward window at home, in the arena and at the port. **i**, Season pattern: port time minus each individual’s four-season average. Table, planned contrasts against 0 (two-sided Wilcoxon signed-rank, Holm over three). Gray squares, a baseline LSTM of 60 units (as many units as NeMoE; 13 seeds; Extended Data Fig. 3): its season split (Summer/Fall minus Spring/Winter) is 0.05 ± 0.01, against 0.16 ± 0.01 for the mice (two-sided Mann–Whitney U test, *P* = 1.8 × 10^−4^; Extended Data Fig. 3k). **j**, Distance of each individual’s season-dependent occupancy from the mouse mean, in units of the median mouse distance (dashed line). Mice, distance to the mean of the other mice; NeMoE, mean distance to each mouse’s leave-one-out mean; open circles, the same seeds with season labels scrambled (9 relabelings). Lines, medians. NeMoE, 1.14 [0.88, 1.56] (13 of 13 seeds within the mouse range); scrambled, 2.57 [1.84, 3.20]. Two-sided Mann–Whitney U test against mice; one-sided paired Wilcoxon signed-rank test, NeMoE versus scrambled. Mean ± s.e.m. unless stated; square brackets, 95% bootstrap CIs. \**P* < 0.05, \*\**P* < 0.01, \*\*\**P* < 0.001; n.s., not significant.

To reverse engineer the computational mechanism that could reproduce such dynamic and context-dependent behavior, we built NeMoE (Fig. 1b). In NeMoE, the inputs (the tone, the agent’s location, its last action, and reinforcement) reach a supervisor network, a single long short-term memory network (LSTM)^45^, and an expert network of three smaller LSTMs (E1–E3). However, NeMoE does not receive an input that identifies the season. A readout of the supervisor network releases four neuromodulators (NMs), which we treat as abstract signals. Receptor filters convert the NM levels into routing weights that mix the experts’ policies (Fig. 1b). The numbers of experts and NMs are free parameters. In a parameter search, NeMoE with a single expert spent about the same time at the port in every season. Three experts were the fewest with which every network on the winter-starting curriculum kept foraging and occupancy was closest to the mice, while two to four NMs gave similar results (Extended Data Fig. 1). One of the NMs, NM1 (an arbitrary choice), is also trained, alongside its routing role, to predict the net outcome (reward minus shock) of each rewarded step, and its readout learns quickly from that prediction error, so that NM1 can hold a running average of the net outcome. Neither the experts’ roles nor how the routing uses the NMs was specified in advance; apart from NM1’s outcome prediction, all weights were learned by reinforcement learning on the mice’s curriculum, block for block. We trained separate NeMoE networks on each curriculum, each starting from different random initial weights. We treat each network, or seed, as one individual, and in every comparison we used as many seeds as there were mice, so that differences between NeMoE and the mice were tested with the same number of individuals on each side.

We analyzed blocks at the end of the curriculum when all four seasons were present, and found that mice spent more of the 20-s reward window at the port in the two large-reward seasons, Summer and Fall, than in Spring and Winter, regardless of shock rate (Fig. 1c,d). NeMoE spent more time at the port in the same two seasons (Fig. 1c,e), although it spent less time at the port than mice in every season. In both, port occupancy rose at the onset of the tone and fell after the reward was removed, and the large-reward seasons were separated from the small-reward ones even prior to the tone (Fig. 1f,g). In Spring and Winter, mice and NeMoE spent more of the window in the arena, and mice also spent more of it at home in Winter (Fig. 1h). We call each individual’s port time in each season minus its own four-season average its season pattern. Mice and NeMoE thus separated Summer and Fall from Spring and Winter by a similar amount, and neither separated Fall from Summer (Fig. 1i).

To test how similarly NeMoE’s and the mice’s occupancy of home, arena and port changed across seasons, we asked whether each NeMoE seed was as close to the average mouse as individual mice were to each other (Fig. 1j). We measured each mouse’s distance from the mean of the other mice, which gives the range of individual mice, and each seed’s distance from the same mouse means (Methods). For all 13 NeMoE seeds, this distance fell within the range of the individual mice, whereas the same seeds with their season labels scrambled were significantly farther from the mice (medians 1.14 for NeMoE and 2.57 scrambled, with 1 = median mouse; two-sided Mann–Whitney U test against mice, *P* = 4.1 × 10^−5^). Winter-starting mice and NeMoE trained on their curriculum showed the same correspondence, including less time at the port in Winter than in Spring (Extended Data Fig. 2a–h). Thus, NeMoE learned to forage across the seasons like the mice, and, as in the mice, reward size had the larger effect.

### A baseline LSTM indiscriminately stays at the port across all seasons

This led us to ask whether the season pattern follows from reinforcement learning alone. We replaced NeMoE’s supervisor network, NMs and experts with a single LSTM, the baseline LSTM, of either 30 units, the size of the supervisor network, or 60 units, as many as all of NeMoE, and trained it with the same inputs, curriculum and learning rule (Extended Data Fig. 3). We tried three learning rates (0.001, 0.004 and 0.016), and the LSTM stayed at the port in every season with each of them. We show 0.004, the learning rate of NeMoE’s experts, which also brought it closest to the mice (Methods). The 30-unit LSTM learned to stay at the port during the reward window, but it did so in every season: it spent about 90% of the window at the port regardless of the season, and its season split (port time in Summer and Fall minus Spring and Winter) was 0.02 ± 0.01, compared with 0.16 ± 0.01 in the mice (Extended Data Fig. 3a–g,k). The season split of the 60-unit LSTM was 0.05 ± 0.01 (Extended Data Fig. 3k). The season-dependent occupancy of the 30-unit LSTM was farther from the mice than NeMoE’s, and scrambling its season labels moved it only a little further (from 1.5 to 1.7, with 1 = median mouse; for NeMoE, from 1.1 to 2.6; Extended Data Fig. 3h and Fig. 1j), so its occupancy carried little information about the season. On the winter-starting curriculum, every 30-unit seed and 11 of 13 60-unit seeds stopped visiting the port within the first nine blocks (Extended Data Fig. 3i). Because NM1 is trained to predict the net outcome, we also gave both LSTMs an extra readout trained like NM1 that the policy never reads (Methods). It left the 30-unit LSTM unchanged and raised the season split of the 60-unit LSTM to 0.08 ± 0.01, still below the mice’s. That LSTM also spent more time at the port than the mice in every season and did not survive the winter-starting curriculum (Extended Data Fig. 3k).

Staying at the port was not a failure to learn. In the model’s reward units, being at the port during the tone paid more than the shocks it cost in every season, so the policy that earns the most is the same in every season. Both baseline LSTMs earned more net reinforcement (reward minus shock) per trial than NeMoE in every season (over all seasons, 27.4 with 30 units and 26.6 with 60 units, versus 17.5; Extended Data Fig. 3j). So a baseline LSTM trained in the same way settled on a season-blind policy that maximizes reward regardless of the shocks, while NeMoE, like the mice, spent less time at the port when reward was small.

### Like the mPFC, NeMoE’s supervisor network, but not its experts, encodes the reward size of each season

We next asked whether mPFC activity carries the seasonal context. Using one-photon calcium imaging, we recorded mPFC activity in 13 of these mice (9 summer-starting, 4 winter-starting) during sessions that contained all four seasons (2,171 units, counted per session). Many units responded to the tone differently depending on the season, and the clearest difference was reward size. We split each unit’s trials into two halves and sorted the units on one half by how well their response separated the large-reward seasons, Summer and Fall, from Spring and Winter. On the held-out half, which played no part in the sorting, the units kept the same order (Spearman *r* = 0.43 between the halves, against 0.10 for a control split of the seasons; Fig. 2a). Sorting the same units by shock rate gave a weaker order (*r* = 0.27, lower than for reward in 12 of 13 mice; two-sided exact Wilcoxon signed-rank test, *P* = 0.0034). In each mouse, about 15% of units were reward-selective and 10% shock-selective, both more than expected by chance, and reward-selective units outnumbered shock-selective units in 10 of 13 mice (Fig. 2b). Reward-selective units were above chance in all 13 mice, both in the 7 whose large reward was signaled by the green light and in the 6 whose large reward was signaled by the UV light (Fig. 2b), so reward selectivity did not depend on the color of the light. Thus, the mPFC represents the seasons, and most strongly by their reward size.

**Figure 2.**
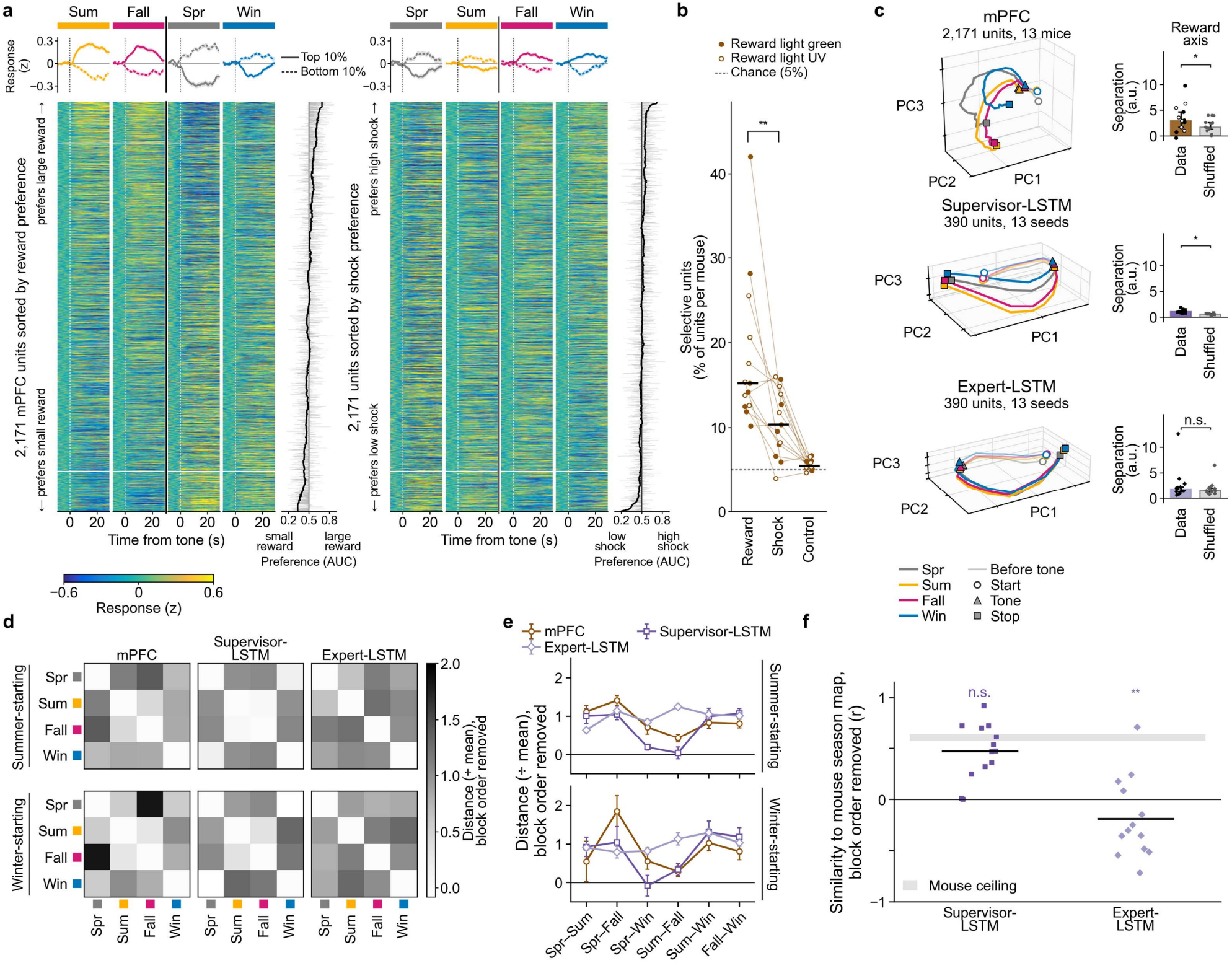
NeMoE’s supervisor network, but not its experts, groups the seasons by reward size in an mPFC-like manner. Mice, 13 imaged in the mPFC (9 summer-starting, 4 winter-starting; 33 sessions with all four seasons); units are counted per session. NeMoE, 9 summer-starting and 4 winter-starting seeds, each mouse compared with the run on its own curriculum; NeMoE, blocks 32–47; mice, all trials of the four-season sessions. **a**, All 2,171 mPFC units, held-out trials: each row is one unit’s response in each season (z-scored activity minus each trial’s pre-tone mean) minus its mean over the four seasons. Units were sorted on alternate trials of each block, and the responses shown are from the remaining trials; left, by reward preference (AUC of the 0–20-s response, Summer and Fall versus Spring and Winter); right, the same units by shock preference (Fall and Winter versus Spring and Summer). AUC, the probability that the response on a trial of the first group exceeds that on a trial of the second (0.5, no preference). Above, mean ± s.e.m. of the top (solid) and bottom (dashed) 10% of rows (217 units each). Strips, each unit’s held-out AUC; black line, running median over 101 units. Dotted lines, tone onset. **b**, Reward-, shock- and control-selective units per mouse (control, Spring and Fall versus Summer and Winter; Methods). Points, mice (filled, large reward signaled by the green light; open, by the UV light; counterbalanced); lines join each mouse’s values; bars, medians; dashed line, 5% (chance). Reward versus shock, two-sided exact Wilcoxon signed-rank test, *P* = 0.0034 (10 of 13 mice); reward- and shock-selective units each above 5%, *P* = 0.0002 (13 of 13) and *P* = 0.0007 (12 of 13). **c**, Season-mean trajectories in the first three principal components (53%, 94% and 96% of the variance for the mPFC, Supervisor-LSTM and Expert-LSTM), drawn for display only and fitted on half of the trials: mPFC pseudo-population (2,171 units), Supervisor-LSTM and Expert-LSTM (390 units each: 30 per seed × 13 seeds). Circle, start; triangle, tone; square, end; pale, before the tone. Bar plots, reward-axis separation of held-out trials, 0–20 s after the tone (arbitrary units, same scale in the three), for the actual seasons (Data) and shuffled seasons (Shuffled; mean of 10,000 relabelings per subject); bars, medians; error bars, 95% bootstrap CIs; points, mice (filled and open as in b) or seeds. Data against shuffled seasons, one-sided permutation test on the median, Holm-corrected over three populations: *P* = 0.032 (mPFC), 0.037 (Supervisor-LSTM) and 0.16 (Expert-LSTM). **d**,**e**, Top, summer-starting; bottom, winter-starting. **d**, Season maps with block order removed: cross-validated distances between season means, divided by their mean, minus the effect of block separation (0.15, 0.23 and 0.72 of the mean distance per block for the mPFC, Supervisor-LSTM and Expert-LSTM; Methods); mean over mice or seeds. **e**, The six season pairs of **d** (mean ± s.e.m.; cross-validated, so values can fall below 0). **f**, Similarity of each mouse’s season profile (**e**) to NeMoE’s (Pearson r over the six pairs). Points, mice (*n* = 13); lines, means; gray, mouse noise ceiling (each mouse against the other mice, lower edge, or all mice, upper edge). Supervisor-LSTM (*r* = 0.47) and Expert-LSTM (*r* = −0.19) against the lower ceiling, two-sided exact Wilcoxon signed-rank test (*P* = 0.34 and 0.0012). \**P* < 0.05, \*\**P* < 0.01, \*\*\**P* < 0.001; n.s., not significant.

We then compared the mPFC with NeMoE’s two networks over all units. We projected held-out trials onto a reward axis, Summer and Fall minus Spring and Winter, fitted on the other trials. The seasons separated along this axis more than with shuffled seasons in the mPFC and in NeMoE’s supervisor network (Supervisor-LSTM), but not in its three experts (Expert-LSTM) (Fig. 2c, bar plots; the trajectories are drawn for display only).

We then asked which seasons each population treated as alike. Because each season appeared as a single block in a session, two seasons could look similar simply because their blocks were close in time. The two block orders let us estimate this effect and remove it (Fig. 2d; Methods). With block order removed, the most similar pair in the mPFC was Summer and Fall, the two large-reward seasons, on both curriculums, and in the Supervisor-LSTM it was also a pair with the same reward size (Fig. 2d,e). The Expert-LSTM grouped no pair by reward size. Accordingly, the season map of the Supervisor-LSTM resembled each mouse’s about as much as the mice resembled one another, whereas that of the Expert-LSTM did not (Fig. 2f).

Together, these results show that the mPFC encodes the seasonal context mainly through reward size, and that in NeMoE the same information sits in the supervisor network that sets the routing weights, not in the experts that carry out the strategies.

### Neuromodulators reweight season-blind experts

To understand why the experts did not carry the reward structure, we analyzed each expert’s own policy. We found that the experts had learned season-blind strategies: in every seed, one expert stayed at the port and the others waited before the tone, at home or in the arena (Extended Data Fig. 4a–c). Each expert’s own port time changed little between seasons (Extended Data Fig. 4d). Instead, the NMs shifted the routing toward the port-staying expert in Summer and Fall and away from it in Spring and Winter, in every seed of both curriculums (Extended Data Fig. 4e,f,i). In summer-starting networks, the expert with the highest overall weight was the home-waiting one, so the experts’ weight ranks differed between curriculums, whereas the strategies and their season-dependent weighting did not (Extended Data Fig. 4b,f).

The routing weights differed by season (Extended Data Fig. 4i), and their weighted sum of the experts’ policies (Extended Data Fig. 4h) reproduced the agent’s policy (Extended Data Fig. 4j). The routing gradually changed over several trials after a season switch rather than at once (Extended Data Fig. 4g). Thus, NeMoE expresses the season by changing the routing weights of season-blind experts, not the experts themselves.

### mPFC dopamine adapts like NeMoE’s prediction error after lean-to-rich switches

Given that NeMoE expressed the seasons through its routing weights, we posited that a learning signal tied to these weights might resemble a neuromodulatory signal in the mouse mPFC. We read out, post hoc, how much reinforcement the agent could expect from its current routing weights. This value, V, is a linear function of the routing weights, fitted to the reward minus shock that followed over the rest of the trial (the return), with whole blocks held out (equation 1 in Methods). From V we computed the temporal-difference prediction error, δ, the difference between what a step delivered and what V expected: positive when the step turned out better than expected and negative when it turned out worse (Fig. 3a)^23^.

**Figure 3.**
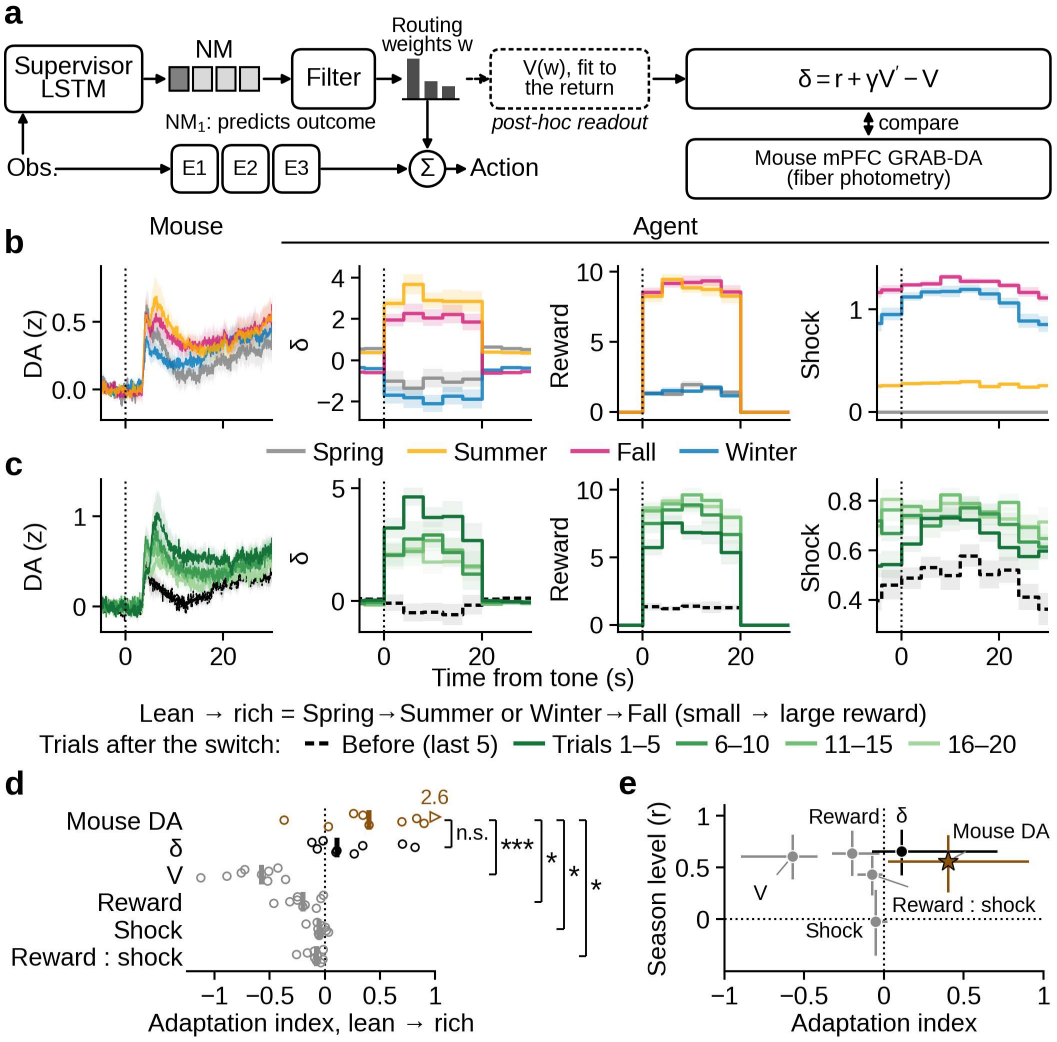
After lean-to-rich seasonal transitions, mPFC dopamine adapts like NeMoE’s prediction error. Mice, 9 with GRAB_DA3h_ in the mPFC (27 four-season sessions). NeMoE, 9 seeds (4 summer-starting, 5 winter-starting, as for the mice), last 16 blocks. **a**, The supervisor LSTM releases the NM, which sets the routing weights w through the receptor filter; w mixes the experts’ policies. NM_1_ (dark) is trained to predict the net outcome of rewarded steps. A post-hoc linear readout of w, fitted to the return with whole blocks held out, gives the value of the current routing weights (V) and its prediction error, δ = r + γV′ − V. Mouse mPFC dopamine (DA) was recorded by fiber photometry. **b**, Responses by season: mouse DA (z-scored, baseline −5 to 0 s) and NeMoE’s δ, reward received and shock received (4-s steps). Dotted line, tone onset. **c**, The same around lean-to-rich switches (Spring→Summer or Winter→Fall; small to large reward): last 5 trials of the previous block (dashed) and trials 1–5 to 16–20 of the new block. **b**,**c**, Mean ± s.e.m.; raw traces. **d**, Adaptation index after lean-to-rich switches, (E − L)/season range: E and L, mean 0–20-s response in trials 1–10 and 11–20 of the new block; season range, range of the individual’s four season means. Points, mice or seeds; bars, medians; arrowhead, one mouse at 2.6. Mouse DA, +0.40 [0.03, 0.90] (median, 95% bootstrap CI; 8 of 9 mice above 0); δ, +0.11 [−0.07, 0.70] (6 of 9 seeds above 0). Each candidate against mice, two-sided exact Mann–Whitney U test, Holm-corrected over five candidates: \**P* < 0.05, \*\*\**P* < 0.001; n.s., not significant (δ, *P* = 0.19). **e**, Adaptation index (median) against season level (mean Pearson r between each mouse’s season means and the candidate’s; mouse DA, each mouse against the others); error bars, 95% bootstrap CIs. Season level does not separate δ from reward received or V; the adaptation index does.

In nine other mice, not the ones used for calcium imaging, we recorded mPFC dopamine (DA) by fiber photometry of the GRAB_DA3h_ sensor^46–48^. During the reward window, mouse DA was higher in Summer and Fall than in Spring and Winter; δ and the reward received differed between seasons in the same way, whereas the shock received was highest in Fall and Winter (Fig. 3b). δ and the reward received diverged after switches from a small-reward to a large-reward season (Spring to Summer or Winter to Fall; hereafter lean-to-rich switches, defined by reward size alone, 7.5 to 15 µL; the shock rate rose or stayed high). Mouse DA responses were largest in the first trials of the new season and declined over the following trials (Fig. 3c), consistent with the adaptation of dopamine responses to the range of available rewards^49^. δ followed a similar course, whereas the reward received rose slightly across trials and the shock received changed little (Fig. 3c).

An adaptation index comparing early with late trials of the new season was positive for DA in 8 of 9 mice and for δ in 6 of 9 seeds; δ did not differ from mouse DA, whereas V, reward, shock and the reward-to-shock ratio all did (Fig. 3d). The adaptation of δ was smaller and more variable than that of DA. Season level alone did not separate δ from the reward received or V, but the adaptation index did (Fig. 3e). Neither DA nor δ adapted after switches that raised the shock rate with reward unchanged (Summer to Fall or Spring to Winter; hereafter safe-to-risky switches; Extended Data Fig. 5a–c). After switches that lowered the reward with the shock rate unchanged (Fall to Winter; rich-to-lean switches), δ adapted in every seed, whereas mouse DA did not adapt consistently (5 of 9 mice), although the two did not differ significantly (Extended Data Fig. 6). Together, these findings suggest that, after lean-to-rich switches, mPFC DA adapted more like the prediction error on the value of NeMoE’s routing weights than like that value or the reward itself.

### Neuromodulated routing enables context-dependent behavior

To directly test the hypothesis that the routing weights set how NeMoE’s behavior changes with the season, we manipulated trained NeMoE agents of both curriculums acutely and compared each with its own intact run (Fig. 4a; Methods). In intact agents, the routing weights changed with the season (Extended Data Fig. 4i).

**Figure 4.**
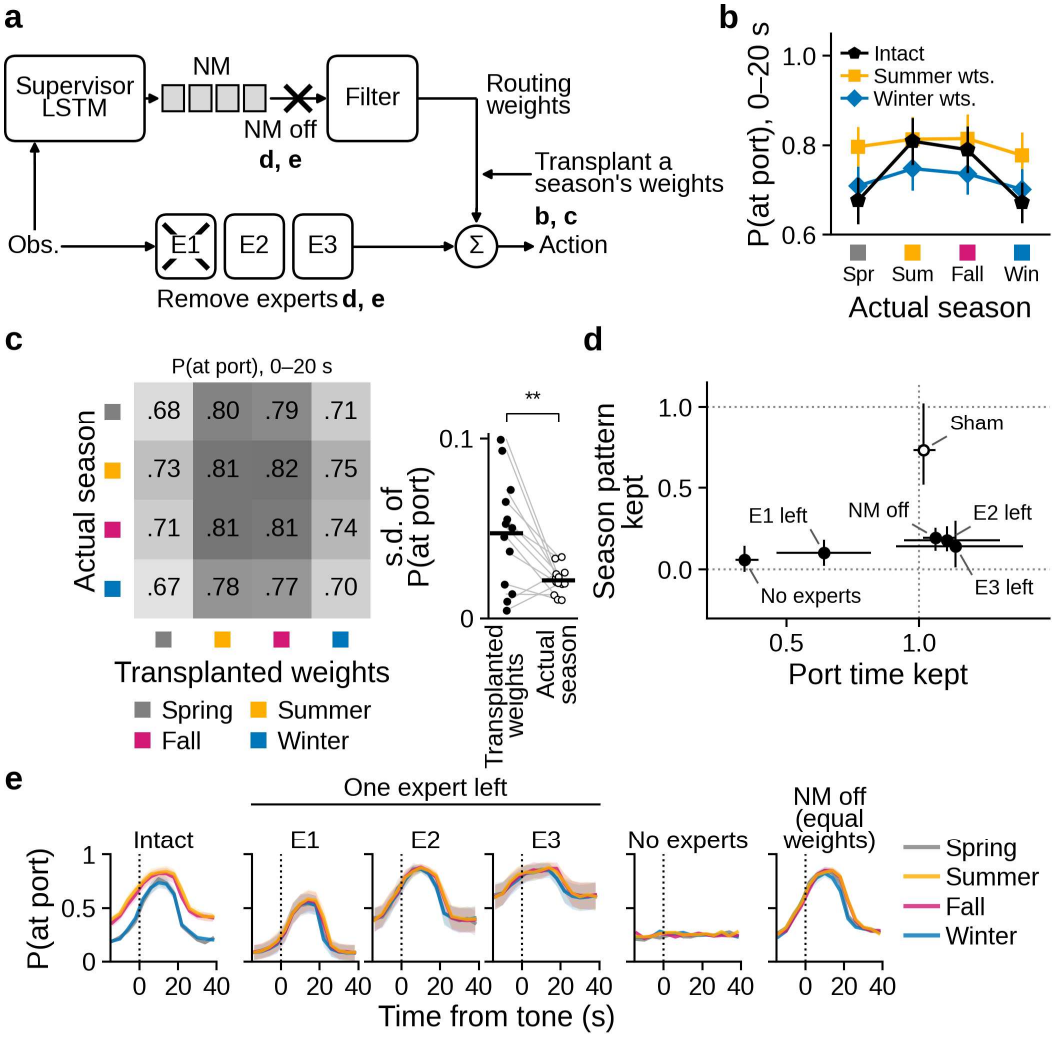
NeMoE’s seasonal behavior is set by the neuromodulator-driven routing weights, not by any single expert. Acute manipulations of summer-starting NeMoE (13 seeds; the Fig. 1 run retrained with weights saved; winter-starting, Extended Data Fig. 7). Each final network is frozen except NM_1_’s readout (Methods), manipulated and run through the schedule, paired with its own intact run; readout, last 16 blocks. Experts are ranked per seed by routing weight (E1 highest). Mean ± s.e.m. over seeds unless stated. **a**, Manipulations and the panels showing them: NM off (receptor-filter weights zeroed, so each expert gets weight 1/3), expert removal and weight transplant. **b**,**c**, Weight transplant: a season’s mean intact routing weights at each trial step, imposed in every trial. **b**, P(at port) by actual season, intact and with Summer or Winter weights (wts.). **c**, Left, every combination of actual season and transplanted weights; numbers, P(at port) in 0–20 s (mean over seeds). Right, per seed, s.d. of P(at port) across transplanted weights and across actual seasons; lines join seeds; bars, means. Behavior follows the weights (11 of 13 seeds; two-sided exact Wilcoxon signed-rank *P* = 0.0046), which carry 0.67 [0.53, 0.80] of the intact season pattern (actual season, 0.24; 95% bootstrap CI). **d**, Season pattern kept (lesioned season profile projected onto the intact one) against port time kept; error bars, 95% bootstrap CIs; open circle, sham (new random draws; 0.73 [0.52, 1.02] of the pattern). NM off keeps 1.06 of the port time but 0.19 of the pattern; one expert alone keeps at most 0.18. **e**, P(at port) around the tone by season: intact, one expert left, no experts (all routing weights 0; destinations chosen uniformly at random, which with movement through the arena and exploration gives P(at port) ≈ 0.25) and NM off (equal weights); dotted line, tone. \**P* < 0.05, \*\**P* < 0.01, \*\*\**P* < 0.001; n.s., not significant.

Imposing one season’s intact routing weights in every trial made behavior follow the transplanted weights rather than the actual season: with Summer weights, agents spent a Summer-like time at the port in every season, and with Winter weights, a Winter-like time (Fig. 4b; Extended Data Fig. 7a). Across all combinations, the transplanted weights carried 0.67 of the intact season pattern in summer-starting agents and 0.90 in winter-starting agents, whereas the actual season carried 0.24 and −0.02 (Fig. 4c; Extended Data Fig. 7b).

Switching the NMs off (NM off), which left the three experts equally weighted, removed most of the difference between seasons’ port entry probabilities: NeMoE agents still went to the port at the tone, but to a similar extent in every season (Fig. 4e; Extended Data Fig. 7d). No single expert was enough to produce the season differences: with any one expert alone, they disappeared and port time was set by that expert’s strategy, and with no experts, agents chose among home, arena and port at random (Fig. 4e; Extended Data Fig. 7d). Across manipulations, NM off kept most of the port time but less than a fifth of the season pattern (each agent’s port time in each season minus its four-season average), and no single expert kept more than a fifth, whereas a sham manipulation (the frozen network run unmanipulated with a different random seed) kept about three quarters (Fig. 4d; Extended Data Fig. 7c). Conversely, removing any one expert kept part of the season pattern, 43–70% in summer-starting agents and 28–74% in winter-starting agents, where the overall port time also shifted (Extended Data Fig. 7e,f). Together, these findings show that the NM-driven routing of season-blind experts, and not any single expert, sets how NeMoE’s behavior changes with the season.

## DISCUSSION

Here we found that a network in which a neuromodulatory signal mixes season-independent strategies reproduced how mice forage when reward and threat change. In a seasonal foraging assay without instructed responses, mice spent about 80% of the reward window at the port in the two large-reward seasons and 61–66% in the two small-reward seasons, regardless of shock rate. NeMoE reproduced this behavior. While its three experts learned strategies that did not depend on the season, its supervisor network learned to release a neuromodulatory signal to set each expert’s routing weight. Every NeMoE seed also fell within the range of the mice in its season-dependent occupancy. A baseline LSTM performing the same assay instead stayed at the port in every season. In the mPFC, about 15% of units in each mouse separated the seasons by reward size and 10% by shock rate, and the population organized the seasons like NeMoE’s supervisor network rather than like its experts. mPFC dopamine was higher in the large-reward seasons and, after a switch to the larger reward, was largest in the first trials and declined over the next ones in 8 of 9 mice. These results suggest that neuromodulation in the PFC may set behavior by controlling the weights of a set of strategies, and not only by teaching the circuit.

Neuromodulators are most often modeled as teaching signals that gate synaptic change, as in reward prediction errors and three-factor learning rules^23,25^, or as signals that set the parameters of learning itself^18^. In NeMoE, by contrast, the season pattern did not require the experts to change. Each expert’s own behavior differed little between seasons. In frozen networks, imposing one season’s routing weights made behavior follow them, and removing the neuromodulators’ influence on the routing largely removed the difference between seasons. No single expert was needed for this difference (Extended Data Fig. 7e,f). The neuromodulatory signal therefore acted as a control signal: it changed what the circuit did with its existing strategies, in line with views in which the level of a neuromodulator sets the operating state of a circuit^13^, such as its gain^27^, its stability^20^ or the vigor of responding^21^. NeMoE’s neuromodulators did not gate its learning, which was driven by separate error signals, chiefly the prediction error of its actor–critic training algorithm (Methods).

Control by a signal that tracks outcomes also accounts for why mice and NeMoE reduced their port time when reward was small. In the model’s reward units, staying at the port during the tone paid more than the shocks it cost in every season (Extended Data Fig. 3j), and the baseline LSTM found this season-blind policy. NeMoE’s routing instead shifted toward strategies that wait away from the port when reward was small, and did so over several trials after a season switch (Extended Data Fig. 4f,g), as expected if it is controlled by a running average of outcomes. A running average of outcomes approximates the average reward rate, which normative accounts propose sets the opportunity cost of time and hence the vigor of responding^21^. The season pattern shared by mice and NeMoE may therefore reflect control by average outcome rather than a failure to maximize reward. For mice, it may also reflect costs that the model does not include, such as effort, satiety or the aversiveness of shock, and we do not interpret it as suboptimal.

Jacobs et al. proposed a mixture of experts in which a gating network weighted a set of expert networks for each input, so that the experts came to specialize on different parts of the problem^34^. Models of motor control and reinforcement learning brought the idea into neuroscience by weighting each module by how well it predicted the current situation, so that the context was inferred rather than given^50–52^. This weight, a responsibility signal, also set how much each module learned^51,52^. Models of the PFC then placed it in a gating loop, with the basal ganglia gating which rule or strategy the PFC holds^53,54^ and the frontal cortex following a few strategies at once, acting on the most reliable one or creating a new one when none fits^29,55^. In DynaMoE^35^, experts were trained one rule at a time, a new expert was added when retuning the gate failed, and the gate chose a single expert at a time. This protects old schemas from interference and yields savings and transfer. But it ties the number of experts to the number of contexts, requires contexts to be discrete and needs a correct action for each expert to learn from, which our foraging assay does not provide. In machine learning, sparse mixtures of experts now send each input to one or a few experts so that very large networks can be trained efficiently^56^, and there the experts do not correspond to contexts.

As in the models of Jacobs et al.^34^ and Wolpert and Kawato^50^, NeMoE weights its experts in graded proportions. Its routing, however, follows a learned, low-dimensional neuromodulatory signal driven by reward and shock, so it needs no correct action. Earlier neuromodulated networks also changed the gains or activity of a single network to produce different behaviors^38–41^, but their signal for each behavior was given or learned with a correct action. A single network can also carry context in its dynamics, with dopamine only training its weights, as in meta-reinforcement-learning accounts of the PFC^32^, but our baseline LSTM, a single network with the same inputs and experience as NeMoE, did not reproduce the mice’s season pattern, even with as many units as NeMoE or with a readout that tracks outcomes like NM1.

NeMoE’s three experts specialized not by season but by strategy (staying at the port, or waiting at home or in the arena), and the four seasons were expressed as different weightings of these strategies. The same three strategies emerged on both curriculums, but how sharply they were separated depended on the curriculum. In winter-starting networks the home-waiting expert almost never went to the port, even during the tone (11–15% of the reward window, against 51–58% in summer-starting networks), and the port-staying expert carried more of the routing weight (0.37–0.68 against 0.14–0.41; Extended Data Fig. 4b). The order of experience therefore shaped how distinct the strategies were and how much each was used, in line with work showing that the order of training changes how quickly recurrent networks learn^57^ and which strategies mice end up with^4^.

DynaMoE placed both the gate and the experts in the PFC^35^. In our data, the season geometry of the mPFC resembled that of NeMoE’s supervisor network, which tracks outcomes and drives the neuromodulatory signal, and not that of its experts. mPFC units showed heterogeneous season tuning rather than one group per season, and the seasons were separated mainly by reward size. This fits a PFC that carries the context, here a reward-based estimate of the current season, as a signal distributed across its population^11,12^. A module per context would need a separate group of units for each season, which we did not see. In this view, the strategies that the context mixes may be implemented downstream of the mPFC or distributed across its population. Dopamine, the one neuromodulator we recorded in the mPFC, had a control-like and a teaching-like part. Its level was higher in the large-reward seasons, as was NeMoE’s routing toward the port-staying strategy, and after lean-to-rich switches it showed a transient that declined like a prediction error. Neuromodulatory systems more generally combine slowly varying, tonic levels with phasic responses^21,27^, and in our data the context-dependent level parallels NeMoE’s control signal.

Some differences between NeMoE and the mice limit these conclusions. The model infers the season from the outcomes of its actions, whereas mice could also use the season lights. Accordingly, NeMoE’s routing changed over several trials after a season switch (Extended Data Fig. 4g). The comparisons with mPFC activity and dopamine are correlational, and the mPFC populations were pooled across sessions.

In natural environments, contexts often change the value of actions, not only the rules that link stimuli to correct responses^1,2^. Our results suggest that a set of reusable strategies, weighted by a neuromodulatory signal that tracks reward and shock, can adapt behavior to such contexts without learning a new strategy for each one.

## METHODS

### Animals and surgery

Male C57BL/6J mice (The Jackson Laboratory; 8–14 weeks old) were group housed on a reverse light cycle and food restricted; procedures were approved by the Salk Institute Institutional Animal Care and Use Committee. Twenty-two mice followed the 47-block curriculum and were analyzed: 13 summer-starting and 9 winter-starting, of which 13 (9 and 4) were imaged and 9 (4 and 5) recorded by photometry. Ten more mice were trained but not analyzed: eight from an earlier cohort that ran a different, 18-session version of the curriculum with shorter early sessions, and two that missed most curriculum sessions. No mouse was excluded for its behavior. Under isoflurane (1–3%), mice received 300 nL of AAV1-syn-jGCaMP7f^58^ in the mPFC (AP +1.9 mm, ML +0.35 mm, DV −2.2 mm) and a gradient-index (GRIN) lens (1 mm diameter × 4 mm length, Inscopix, implanted AP +1.9 mm, ML +0.35 mm, DV −2.0 mm), with a baseplate fixed about 4 weeks later, or 500 nL of AAV_9_-syn-GRAB_DA3h_^46–48^ in the mPFC (AP +1.9 mm, ML +0.35 mm, DV −2.5 and −2.2 mm) and an optic fiber (400-µm core, NA 0.37; Neurophotometrics) above it (DV −2.1 mm).

### Seasonal foraging assay

Mice foraged in a MedPC box (Med Associates) with a safe home area designated by a plastic platform secured on top of the shock grid, a foraging area with a shock grid and a reward port (Fig. 1a). On each trial, a 20-s tone (5 kHz, 80 dB) signaled Ensure at the port, removed by vacuum at tone offset. Seasons crossed reward size (7.5 or 15 µL) with the rate of random footshocks in the foraging area (none, or about every 8 or 3 s; 0.08–0.14 mA, titrated per mouse to maintain port entry behavior on a target proportion of trials, 0.5 s in duration) and were cued by ambient green and ultraviolet lighting within the box (none in Spring, both in Fall, one each in Summer and Winter, counterbalanced). After four reward-context (Spring) sessions, in which mice learned the tone–reward association, and shock titration, mice ran the 47-block curriculum in 14 sessions of 70 trials (Fig. 1a); each of the last four sessions (blocks 32–47) had one block of each season, in one of two orders. Location was tracked from video with SLEAP^59^.

### Calcium imaging and fiber photometry

Calcium activity was recorded in every session with a UCLA Miniscope V4 (github.com/Aharoni-Lab/Miniscope-v4), the current version of the open-source miniscope first described by Cai et al.^60^, at 30 Hz, synchronized to video by TTL pulses; motion was corrected with NoRMCorre^61^, and units were extracted with CNMF-E^62^. GRAB_DA3h_ fluorescence (470-nm and 415-nm isosbestic excitation) was recorded in every session with a Neurophotometrics FP3002 system, synchronized to EthoVision XT (Noldus) video by TTL pulses.

### NeMoE: simulated assay

The assay was simulated in discrete steps. A trial had 15 steps, five before the tone, five during it, when reward was available, and five after it; trials were back to back, and the agent returned home at the end of each trial. Each step was treated as 4 s, so that the tone steps matched the 20-s reward window. The agent chose a destination (home, arena or port) and moved one location per step along home–arena–port. Each step at the port during the tone gave a reward drawn on that step (Summer and Fall, 13.5 with probability 0.9, otherwise 1.35; Spring and Winter, the reverse), and each step outside home gave a shock drawn on that step (Spring, none; Summer, 0.15 with probability 0.9, otherwise 1.5; Fall and Winter, 1.5 with probability 0.9, otherwise 0.15). Reinforcement was reward minus shock. The 11-dimensional observation comprised the previous reinforcement, scaled to [0, 1]; the previous action and the current location, one-hot; the time within the trial; a tone indicator; and two context-cue inputs held at −1, so no input identified the season.

### NeMoE: architecture

NeMoE extends gated mixture-of-experts architectures^34,35^. A supervisor LSTM^45^ of 30 units read the observation, and a sigmoid readout of its hidden state gave target levels n* of four neuromodulators, which they followed through an asymmetric low-pass filter, n_t_ = n_t−1_ + α(n*_t_ − n_t−1_), with α = 0.3 when rising and 0.1 when falling. A bias-free receptor filter W_f_ (4 × 3) converted the neuromodulator levels, relative to their slow running mean c (exponential, rate 9.52 × 10^−5^ per step), into routing weights w = softmax(W_f_^T^(n − c)). Three expert LSTMs of 10 units read the same observation, each with a softmax policy head and a linear value head. The agent’s policy was π(a) = Σ_k_ w_k_π_k_(a), a mixture of probabilities rather than logits, and its value was V = Σ_k_ w_k_V_k_. Recurrent states and neuromodulator levels were never reset.

### NeMoE: learning

The agent took a uniformly random action with probability 0.07 and otherwise sampled from π. Networks were trained by an advantage actor–critic method^63^ in windows of two trials, with back-propagation through time within each window. Returns were discounted sums of reinforcement to the end of the trial (γ = 0.5), and advantages G − V, computed with each expert’s own value for that expert and with the mixture value otherwise, were centered within each window and scaled by a running s.d. Each expert was trained on its own policy, value and entropy losses (coefficients 1, 0.5 and 0.1), weighted by its responsibility max(w_k_, 0.01), plus a hinge, 10 Σ_i<j_ max(0, 0.6 − D_ij_)^2^, on the total-variation distance D_ij_ between expert policies, which keeps the experts distinct without assigning them roles. The receptor filter and supervisor were trained on the mixture’s policy and entropy losses; the supervisor’s loss also included a penalty of 0.03 on the squared neuromodulator readout and an outcome-prediction term, 3.62 Σ_t_ m_t_(n_1,t_ − y_t_)^2^, in which NM1 predicts the net outcome y_t_ = (reward − shock)/13.5 of rewarded steps (m_t_ = 1) from inputs that carry only earlier outcomes. Each network had its own Adam optimizer^64^ (learning rates 0.004 for the experts, 0.0136 for the filter and 0.0008 for the supervisor; gradients clipped per tensor at norm 1). After each update, the readout of NM1 took an additional unclipped gradient step (learning rate 1.0) on the prediction error, so that its weights hold a running average of recent outcomes.

### NeMoE: training, control network and manipulations

Networks were trained on the mice’s 47-block curriculums (980 trials, summer-starting or winter-starting), with learning on throughout; the reward-context sessions and shock titration were not simulated. Behavior and activity were analyzed from the training run in blocks 32–47. We trained 13 networks per curriculum (seeds 1000–1012); none stopped foraging (less than 5% of the tone window at the port in every block to the end), and each comparison used as many networks as mice. The baseline LSTM (Extended Data Fig. 3) was NeMoE with a single expert of 30 or 60 units whose routing weight was always 1, without the neuromodulator terms or the diversity hinge, trained identically; its learning rate (0.004) was chosen from 0.001, 0.004 and 0.016 (40 networks each) as the one whose behavior was closest to the mice (Fig. 1j). For outcome tracking (+ OT; Extended Data Fig. 3k), each baseline LSTM was given a one-unit sigmoid readout of its hidden state, filtered like the neuromodulators (α = 0.3 rising, 0.1 falling) and trained like NM1: the term 3.62 Σ_t_ m_t_(o_t_ − y_t_)^2^ in the LSTM’s loss, an extra unclipped gradient step of learning rate 1.0 on the readout after each update, and a penalty of 0.0075 on its squared readout, NM1’s share of the supervisor’s penalty. The policy and value never read it. It differed from NM1 in starting at 0.5 instead of a random level and in sharing the LSTM’s Adam learning rate (0.004; NM1, 0.0008). With 60 units, the LSTM with outcome tracking was about as far from the mice as NeMoE in Fig. 1j (1.15 [0.91, 1.47], with 1 = median mouse), but it spent more of the reward window at the port than the mice in every season (0.80–0.91 versus 0.61–0.81). The numbers of experts and NMs were chosen by a parameter search (Extended Data Fig. 1): one, two, four or five experts with four NMs, and one, two, three, six or eight NMs with three experts (40 summer-starting and 13 winter-starting networks each), with every other setting as tuned for three experts and four NMs. In Extended Data Fig. 3i, a network had stopped visiting the port from the first block after which its P(at port) in the reward window stayed below 0.05; in Extended Data Fig. 3j, net reinforcement per trial was the sum of rewards and shocks (negative) over a trial’s steps, averaged over blocks 32–47.

For the in silico manipulations (Fig. 4, Extended Data Fig. 7), networks retrained with their weights saved (behavior matched the original runs, *r* = 1.00 and 0.99) were frozen and run through the whole schedule, intact or manipulated. In every run, only NM1’s readout kept its fast update, as in training, so that the intact runs behaved as in training: NM1 holds its running average of recent outcomes in these readout weights, and with them frozen as well, NM1 stayed at its last-block level and intact networks kept only 19% of the season difference in port time they showed in training (Summer and Fall minus Spring and Winter, P(at port) in 0–20 s; winter-starting, none), against 76% (winter-starting, 56%) with the readout updating. NM off set the receptor-filter weights to zero (routing weights 1/3); expert removal set the removed experts’ routing weights to zero and renormalized the rest; the weight transplant replaced the routing weights at each step by the network’s own mean weights at that step in one season; the sham used a different random seed. Port time kept was the ratio of lesioned to intact four-season mean P(at port), summed over networks; season pattern kept was the slope, through the origin and pooled over networks, of the lesioned on the intact season profile. For the transplant, each network’s P(at port) was tabulated by actual season and transplanted weights, and the s.d. of the table’s column means (effect of the weights) was compared with that of its row means (effect of the season). The share of the intact season pattern carried by the weights was the slope, through the origin and pooled over networks, of the centered column means on the intact season pattern; the share carried by the season used the row means.

For Fig. 3, the value of the routing weights was V_t_ = b_0_(s) + b_1_(s) w_1,t_ + b_2_(s) w_2,t_ (1), where s is the step within the trial and w_1_, w_2_ are two of the three routing weights (the third is fixed by their sum). The coefficients were fitted for each step by least squares to the return to the end of the trial, G_t_ = Σ_u≥t_ γ^u−t^ r_u_ (γ = 0.5), with whole blocks held out (fivefold), and δ_t_ = r_t_ + γV_t+1_ − V_t_, with V = 0 after the last step. The agent uses neither.

### Behavioral and model analyses

P(at port) was the fraction of the 0–20-s window (steps 5–9) at the port, averaged over the trials of blocks 32–47. The season pattern was each season’s port fraction minus the four-season mean, with three planned contrasts: Summer and Fall versus Spring and Winter, Fall versus Summer and Winter versus Spring. For Fig. 1j, each individual’s season-by-location occupancy table, centered on each location’s four-season mean, was compared by root-mean-square distance with the mean of the other mice (mice) or with each mouse’s leave-one-out mean, averaged over mice (networks), in units of the median mouse distance; scrambled controls permuted each network’s season labels (nine derangements). Experts were ranked by their mean routing weight over steps 5–9; the neuromodulatory drive to expert k was z_k_ − mean_j≠k_ z_j_, with z = W_f_^T^(n − c); the effective number of experts was 1/mean(Σ_k_ w_k_^2^); and NM1’s timescale was that of the exponential running average of the net outcome of rewarded steps that correlated best with NM1.

### Neural analyses

Unit traces were z-scored by their pre-tone frames, binned at about 1 s and baseline-subtracted per trial. Analyses used all 2,171 units of the 33 four-season sessions, counted per session; network populations were the supervisor (Supervisor-LSTM) and concatenated expert (Expert-LSTM) hidden states of 9 summer-starting and 4 winter-starting networks. For each unit, the trials of each block were split into alternate halves, and its preference for a split of the seasons was the area under the ROC curve (AUC) of its 0–20-s responses, the probability that the response on a trial of the first group exceeds that on a trial of the second. The splits were reward (Summer and Fall versus Spring and Winter), shock (Fall and Winter versus Spring and Summer) and a control (Spring and Fall versus Summer and Winter) that has the same block structure but splits neither reward nor shock. In Fig. 2a, units were sorted by their AUC on one half of the trials, and the responses shown are from the other half. A unit was selective for a split when its |AUC − 0.5| on all trials of its session exceeded the 95th percentile of that session’s control values; percentages were computed per session and averaged per mouse (Fig. 2b). Trajectories (Fig. 2c) used trials from the fifth trial of each block onward (block positions counted in the full behavioral session) and were held-out projections onto the first three principal components, drawn for display only. For the reward axis (Fig. 2c, bar plots), held-out trials were projected onto the difference between the Summer and Fall and the Spring and Winter means, fitted on the other half over all units, 0–20 s after the tone, and compared with 10,000 relabelings of the seasons. Tested over time, the reward axis separated the seasons in all three populations (mPFC, 3–29 s after the tone; Supervisor-LSTM, 4–40 s; Expert-LSTM, 8–24 s; cluster-based permutation tests, *P* = 2 × 10^−4^, 0.003 and 0.007), whereas a shock axis (Fall and Winter minus Spring and Summer) separated them in no population (*P* ≥ 0.35). Season distances (Fig. 2d–f) were cross-validated squared Euclidean distances between split-half season means in the principal components that explained 85% of the variance in the 0–20-s analysis window (fitted per session on half of the trials), divided by their mean absolute value, with the effect of block separation, estimated from the two block orders, removed; each mouse’s profile was correlated with that of the networks on its curriculum and compared with a leave-one-out noise ceiling.

### Dopamine analyses

In the 27 four-season sessions of 9 mice that passed a quality threshold (appropriate fiber placement in the mPFC, and adequate viral expression), the 470-nm signal was fitted to the 415-nm reference by one robust regression per session, converted to ΔF/F, z-scored and baseline-subtracted per trial (−5 to 0 s); responses were 0–20-s means. After lean-to-rich switches (Spring to Summer, Winter to Fall) or safe-to-risky switches (Summer to Fall, Spring to Winter), the adaptation index was (E − L)/R, where E and L are the mean responses in trials 1–10 and 11–20 of the new block and R is the range of the individual’s season means (sign reversed for safe-to-risky switches). NeMoE signals (δ, V, reward, shock and the reward-to-shock ratio of their running averages) came from 4 summer-starting and 5 winter-starting networks, one per mouse. Season level (Fig. 3e) was the Pearson r of each mouse’s four season means with the mean profile of the networks on its curriculum or, for dopamine, of the other mice.

### Statistics

Each mouse or network contributed one value per measure, and mice and networks were never pooled within a test. Within-individual comparisons used two-sided Wilcoxon signed-rank tests (exact, or an exhaustive permutation test with tied values), and mice and networks were compared with two-sided Mann–Whitney U tests. Permutation *P* values were (1 + the number of null values at least as extreme)/(1 + the number of permutations). Holm corrections were applied within the families stated in the legends, and confidence intervals are 95% percentile bootstrap intervals over individuals.

## DATA AND CODE AVAILABILITY

The NeMoE and analysis code are available from the corresponding author upon request and will be made public when the article is published in a peer-reviewed journal.

## AUTHOR CONTRIBUTIONS

**Sounak Mohanta:** Conceptualization; Data curation; Formal analysis; Methodology; Project administration; Software; Validation; Visualization; Writing – original draft; Writing – review & editing.

**Kanha Batra:** Conceptualization; Methodology; Project administration; Software; Writing – review & editing.

**Anousheh Bakhti-Suroosh:** Conceptualization; Data curation; Formal analysis; Investigation; Methodology; Project administration; Software; Visualization; Writing – review & editing.

**Clara N. Yi:** Data curation; Investigation; Writing – review & editing.

**May G. Chan:** Data curation; Investigation; Writing – review & editing.

**Ruby Tseng:** Data curation; Investigation; Writing – review & editing.

**Kelbi Banducci:** Data curation; Investigation; Writing – review & editing.

**Jiaqi Zhang:** Data curation; Software; Writing – review & editing.

**Sophie E. Poelmann:** Data curation; Investigation; Writing – review & editing.

**Christopher R. Lee:** Data curation; Investigation; Methodology; Software; Writing – review & editing.

**Tanisha Roy:** Data curation; Investigation; Writing – review & editing.

**Kelly Chang:** Data curation; Investigation; Writing – review & editing.

**Tristan B. Tuazon:** Investigation; Writing – review & editing.

**Romy Wichmann:** Resources; Writing – review & editing.

**Caroline Jia:** Writing – review & editing.

**Ben Tsuda:** Conceptualization; Writing – review & editing.

**Bryan Nielsen:** Resources.

**Laurel R. Keyes:** Software; Validation; Writing – review & editing.

**Yulong Li:** Resources; Writing – review & editing.

**Talmo Pereira:** Conceptualization; Resources; Writing – review & editing.

**Terrence J. Sejnowski:** Conceptualization; Writing – review & editing.

**Kay M. Tye:** Conceptualization; Funding acquisition; Project administration; Supervision; Writing – review & editing.

## ACKNOWLEDGEMENTS

We thank Minel Arinel and Darik O’Neil for testing the NeMoE code. This article is subject to HHMI’s Open Access to Publications policy. HHMI lab heads have previously granted a nonexclusive CC BY 4.0 license to the public and a sublicensable license to HHMI in their research articles. Pursuant to those licenses, the author-accepted manuscript of this article can be made freely available under a CC BY 4.0 license immediately upon publication.

## EXTENDED DATA

**Extended Data Figure 1.**
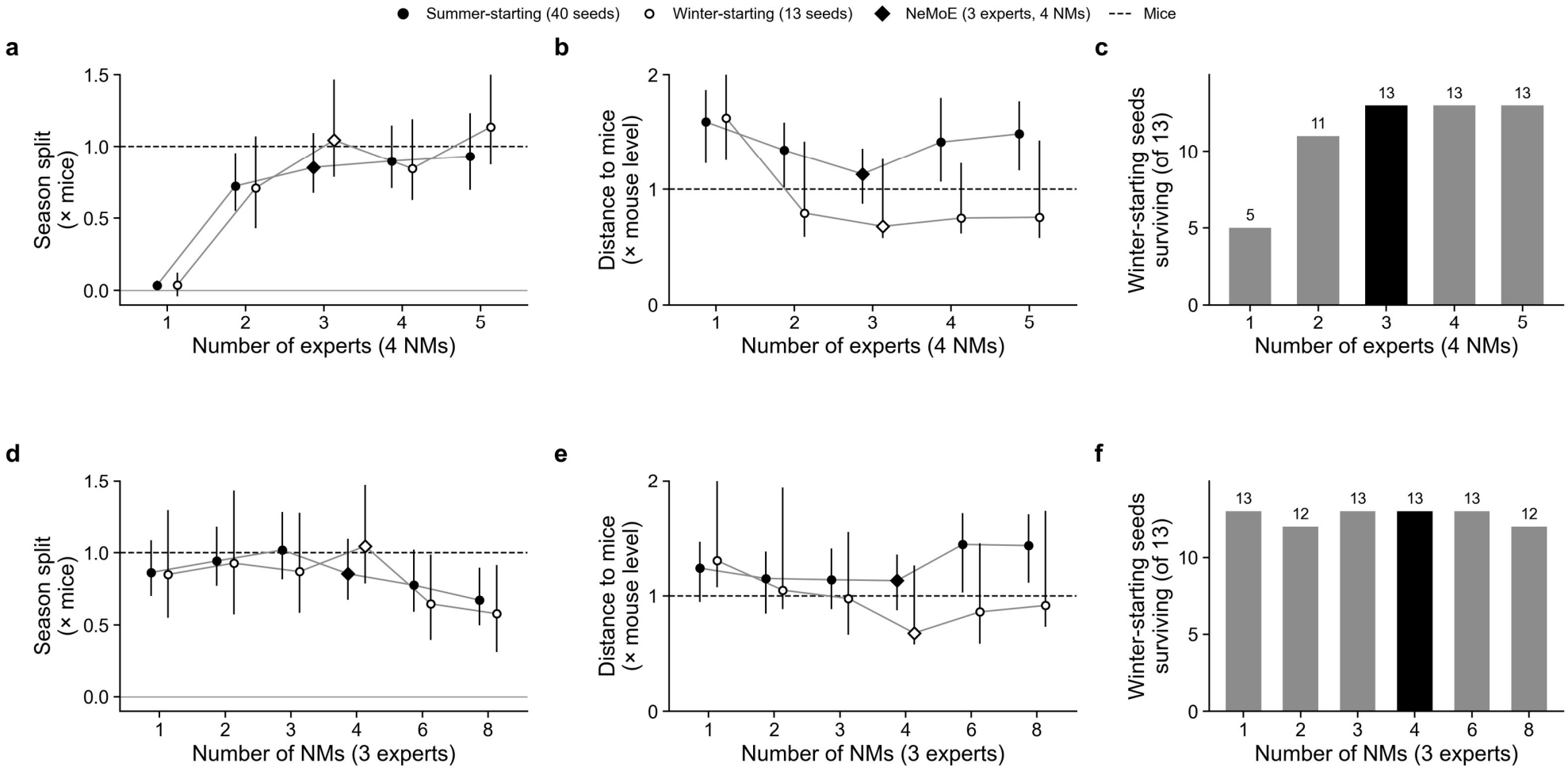
NeMoE needs more than one expert to reproduce the mice’s season pattern, but not a particular number of neuromodulators. NeMoE trained with 1–5 experts (4 NMs; **a**–**c**) or 1–8 NMs (3 experts; **d**–**f**); every other setting as in Fig. 1, where it was chosen for 3 experts and 4 NMs (Methods). Filled circles, summer-starting curriculum, 40 seeds per setting, against the 13 summer-starting mice; open circles, winter-starting curriculum, 13 seeds per setting, against the 9 winter-starting mice. Black diamonds, NeMoE as in the rest of the paper (3 experts, 4 NMs; summer-starting, the 40-seed run whose first 13 seeds are those of Fig. 1; winter-starting, the 13 trained seeds, of which Extended Data Fig. 2 shows 9). Analyzed blocks 32–47; all surviving seeds. **a**,**d**, Season split, Summer and Fall minus Spring and Winter P(at port) in 0–20 s, relative to the mice’s (mean over seeds). **b**,**e**, Occupancy distance to the mice, as in Fig. 1j, relative to the median mouse (median over seeds). Dashed lines, mice. **a**,**b**,**d**,**e**, Error bars, 95% bootstrap CIs of the ratio, seeds and mice resampled independently. **c**,**f**, Winter-starting seeds, of 13 trained, that kept visiting the port (a seed collapsed if P(at port) fell below 0.05 and stayed there to the end of the curriculum); black bars, NeMoE. With one expert, the season split almost vanished (0.03 [0.00, 0.07] relative to the mice) and 5 of 13 winter-starting seeds survived; three experts were the fewest that matched the mice in split, occupancy and survival; six or eight NMs reduced the split.

**Extended Data Figure 2.**
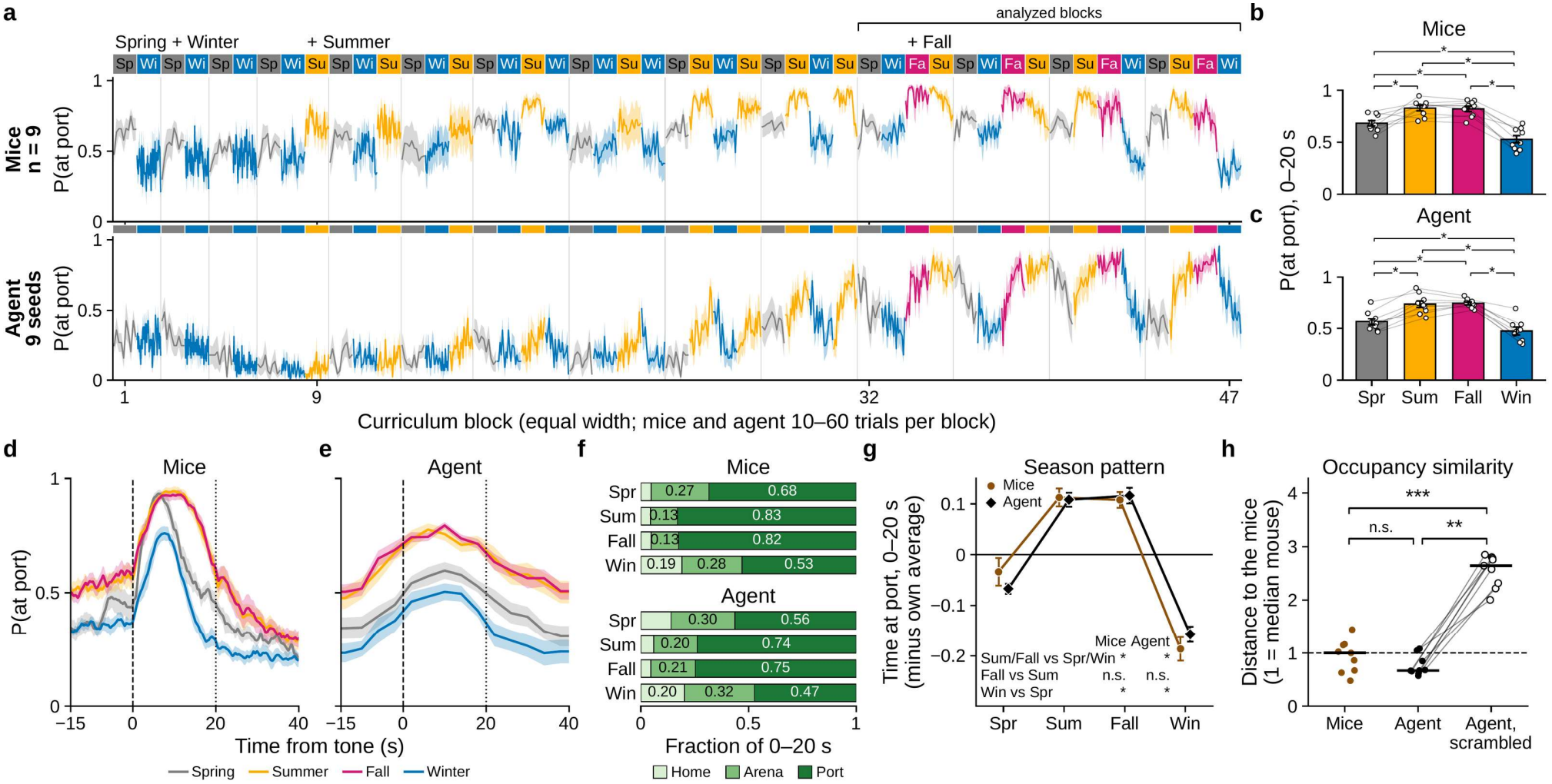
On the winter-starting curriculum, NeMoE matches the mice’s season pattern. Winter-starting mice (*n* = 9) and NeMoE trained on their curriculum (Summer and Winter swapped relative to Fig. 1; 9 seeds). Panels as in Fig. 1c–j; **b**–**h**, analyzed blocks 32–47. **a**, P(at port) in the 0–20-s reward window across the curriculum; blocks drawn at equal width. **b**,**c**, P(at port) per season, mice (**b**) and NeMoE (**c**). Bars, means; circles, individuals. Two-sided exact Wilcoxon signed-rank tests, Holm-corrected over six pairs (with *n* = 9 the smallest attainable adjusted P is 0.023); unmarked pairs, *P* ≥ 0.05. **d**,**e**, P(at port) around the tone (NeMoE, one 4-s bin per step); dashed line, tone; dotted line, end of reward. **f**, Fraction of the reward window at home, in the arena and at the port. **g**, Season pattern (port time minus each individual’s four-season average); table, planned contrasts against 0 (two-sided Wilcoxon signed-rank, Holm over three). **h**, Occupancy distance, as in Fig. 1j. NeMoE, 0.67 [0.57, 1.21] (9 of 9 seeds within the mouse range); scrambled, 2.64 [2.17, 4.15]. Two-sided Mann–Whitney U test against mice; one-sided paired Wilcoxon signed-rank test, NeMoE versus scrambled. Mean ± s.e.m. unless stated; square brackets, 95% bootstrap CIs. \**P* < 0.05, \*\**P* < 0.01, \*\*\**P* < 0.001; n.s., not significant.

**Extended Data Figure 3.**
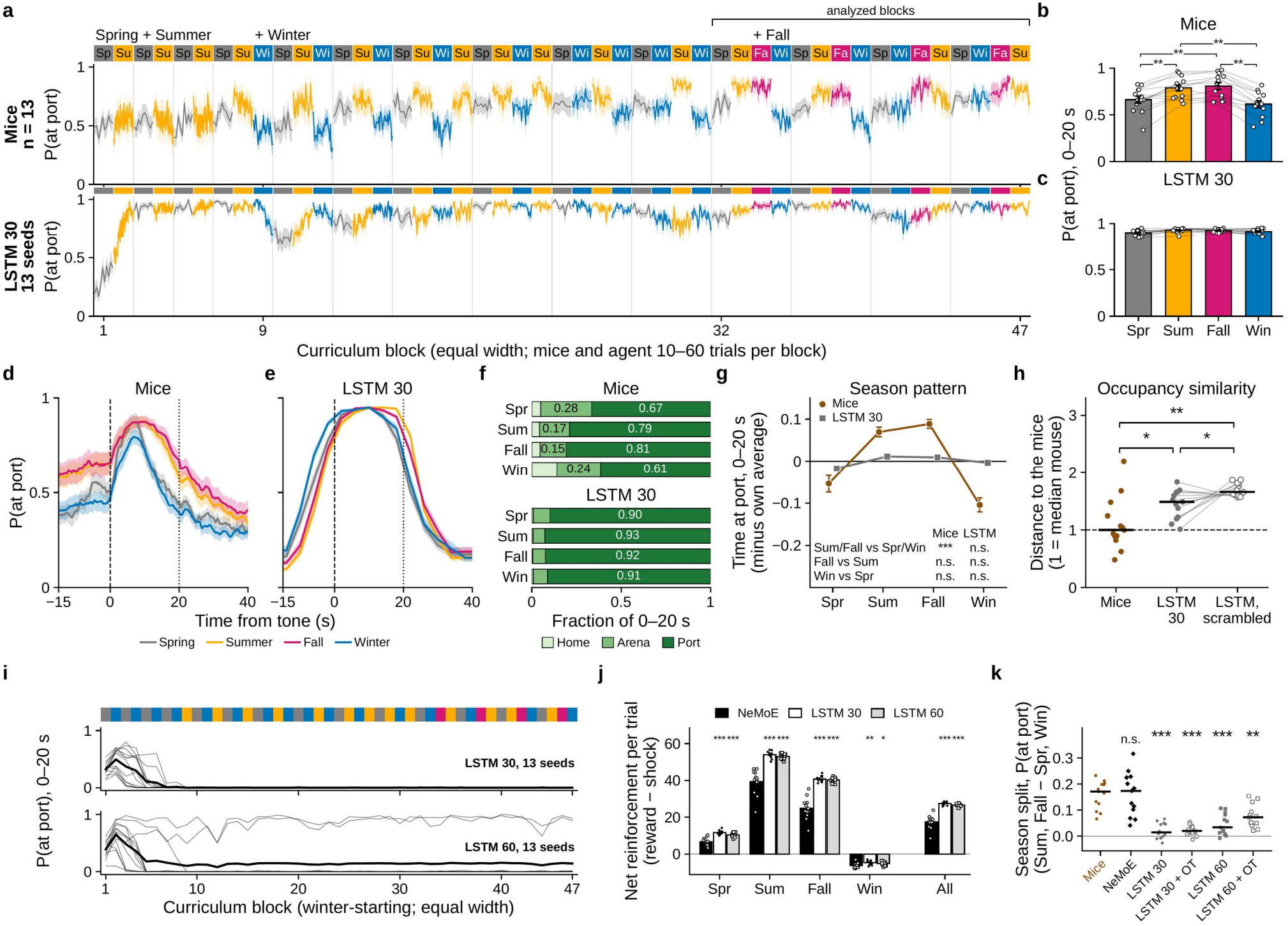
Baseline LSTMs with the same inputs and training do not learn the mice’s seasonal preference. Summer-starting mice (*n* = 13; as in Fig. 1) and single LSTMs (13 seeds each) in place of NeMoE’s supervisor network, NMs, receptor filters and experts, with the same inputs, curriculum and learning rule (learning rate 0.004, chosen from 0.001, 0.004 and 0.016 as the one closest to the mice in **h**, 40 seeds each): LSTM 30, with 30 units as in NeMoE’s supervisor network (**a**–**k**), and LSTM 60, with 60 units as in all of NeMoE’s LSTMs together (**i**–**k**). In **k**, both LSTMs also with outcome tracking (+ OT): an extra one-unit readout of the LSTM trained like NM1 (same target, smoothing and learning rule; Methods) to predict the net outcome of each rewarded step, never read by the policy or value. Panels **a**–**h** (LSTM 30, gray in **g** and **h**, the same gray as the baseline LSTM in Fig. 1i) as in Fig. 1c–j; **b**–**h**, **j** and **k**, analyzed blocks 32–47. **a**, P(at port) in the 0–20-s reward window across the curriculum; blocks drawn at equal width. **b**,**c**, P(at port) per season, mice (**b**) and LSTM (**c**; 0.90–0.93 in every season). Bars, means; circles, individuals. Two-sided exact Wilcoxon signed-rank tests, Holm-corrected over six pairs; unmarked pairs, *P* ≥ 0.05. **d**,**e**, P(at port) around the tone (LSTM, one 4-s bin per step); dashed line, tone; dotted line, end of reward. **f**, Fraction of the reward window at home, in the arena and at the port (LSTM fractions below 0.15 not written). **g**, Season pattern (port time minus each individual’s four-season average); table, planned contrasts against 0 (two-sided Wilcoxon signed-rank, Holm over three). **h**, Occupancy distance, as in Fig. 1j. LSTM, 1.49 [1.11, 1.81] (13 of 13 seeds within the mouse range); scrambled, 1.66 [1.30, 1.97]. Two-sided Mann–Whitney U test against mice; one-sided paired Wilcoxon signed-rank test, LSTM versus scrambled. **i**, Winter-starting curriculum, the 13 trained seeds of LSTM 30 (top) and LSTM 60 (bottom): P(at port) in the reward window per block, blocks drawn at equal width; thin lines, seeds; thick line, mean; ribbon, season. Every LSTM 30 seed and 11 of 13 LSTM 60 seeds stopped visiting the port within the first nine blocks (P(at port) < 0.05 to the end of the curriculum). **j**, Net reinforcement per trial (reward − shock) by season and over all seasons, NeMoE (black bars, white points; the 13 summer-starting seeds of Fig. 1), LSTM 30 (white bars, black points) and LSTM 60 (gray bars, open squares), in the model’s reinforcement units (per 4-s step: reward 13.5 or 1.35 at the port during the tone; shock 1.5 or 0.15 outside home; Methods). Bars, means; points, seeds. Each LSTM versus NeMoE, two-sided Mann–Whitney U test, Holm-corrected over four seasons and two LSTMs (all seasons, uncorrected). **k**, Season split per mouse or seed: P(at port) in 0–20 s, Summer and Fall minus Spring and Winter, analyzed blocks; mice, brown circles; NeMoE, black diamonds; LSTMs, gray (circles, 30 units; squares, 60 units; filled, plain; open, + OT); lines, medians. Relative to the mice: NeMoE, 1.02 [0.72, 1.39]; LSTM 30, 0.13 [0.03, 0.24]; LSTM 30 + OT, 0.14 [0.08, 0.22]; LSTM 60, 0.29 [0.16, 0.44]; LSTM 60 + OT, 0.48 [0.34, 0.68]. Each model against mice, two-sided Mann–Whitney U test, Holm-corrected over five models. Mean ± s.e.m. unless stated; square brackets, 95% bootstrap CIs. \**P* < 0.05, \*\**P* < 0.01, \*\*\**P* < 0.001; n.s., not significant.

**Extended Data Figure 4.**
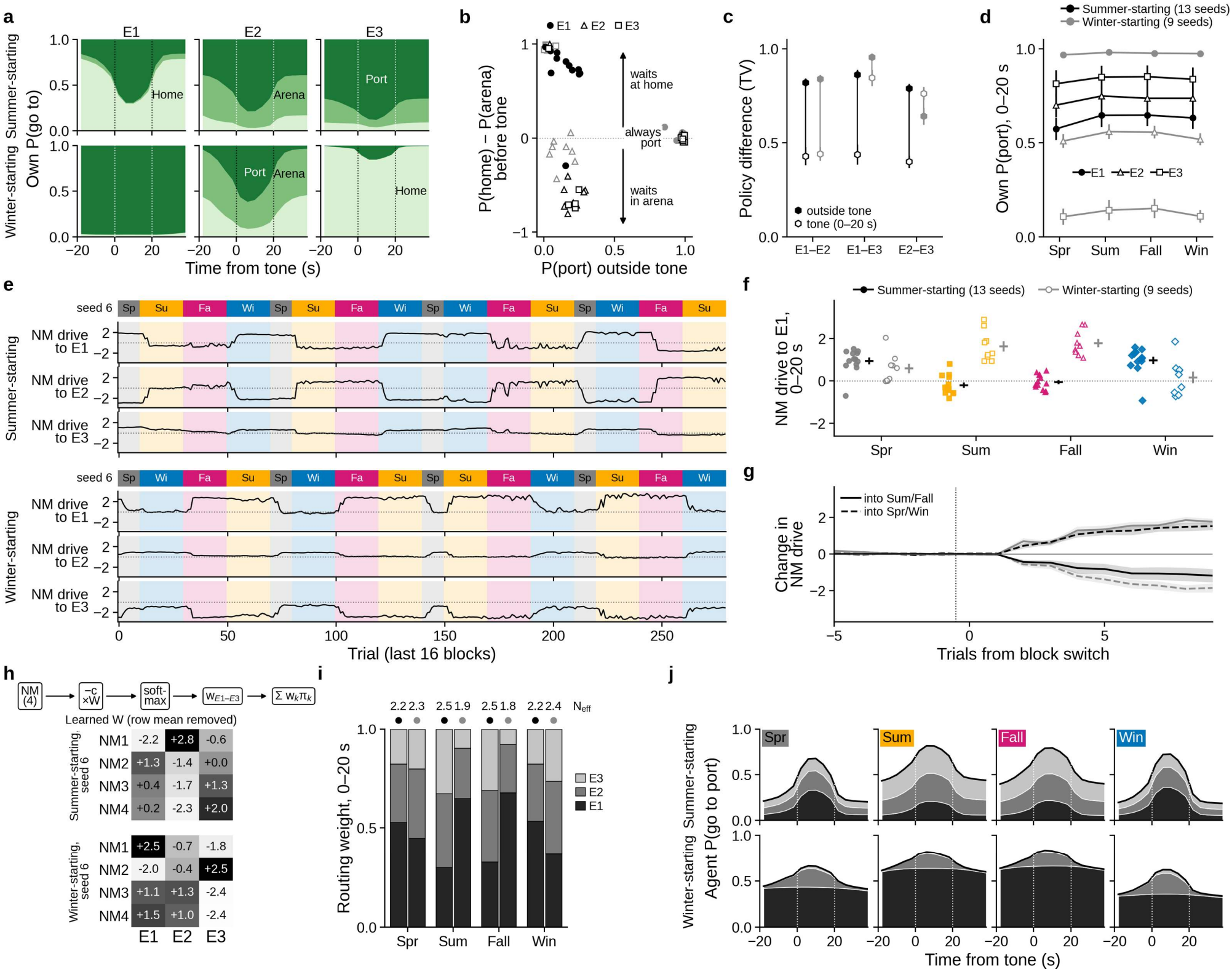
NeMoE’s experts learn season-blind strategies that the neuromodulators reweight by context. Training logs, last 16 blocks (learning on): summer-starting NeMoE (black; 13 seeds) and winter-starting NeMoE (gray; 9 seeds). Experts are ranked per seed by mean routing weight in 0–20 s (E1 highest). **a**,**e**,**h**,**j**, Top, summer-starting; bottom, winter-starting. Mean ± s.e.m. over seeds unless stated. **a**, Each expert’s own probability of going home, to the arena or to the port; dotted lines, 0 and 20 s. **b**, Strategy of each expert: own P(port) outside the tone against own P(home)–P(arena) before it; points jittered for visibility (by up to ±0.03 in x and ±0.06 in y, always inward at the axis bounds). Every seed has one expert that always goes to the port; the others wait at home or in the arena before the tone. Which expert learns which strategy is not specified and differs between seeds: the port-staying expert is E1 in 9 of 9 winter-starting seeds, whereas in summer-starting seeds E1 is the home-waiting expert (11 of 13) and the port-staying expert is E3 (8), E2 (4) or E1 (1). By strategy rather than rank, the port-staying expert spent 97–100% of the reward window at the port on both curriculums, whereas the home-waiting expert spent 51–58% in summer-starting and 11–15% in winter-starting networks; the port-staying expert carried 0.14–0.41 (summer-starting) and 0.37–0.68 (winter-starting) of the routing weight across seasons. **c**, Total-variation distance between the policies of expert pairs outside (filled) and during (open) the tone. **d**, Each expert’s own P(port) in 0–20 s by season (Summer minus Winter ≤ 0.04). **e**, Example seeds (summer-starting seed 6, winter-starting seed 6). NM drive to E1, E2 and E3, the routing-logit advantage the NMs give each expert; for E1, (NM − c)·(W_E1_ − mean(W_E2_, W_E3_)), with W the receptor filter and c a slow running center. The three drives sum to zero. Shading, season. **f**, NM drive to E1 by season; points, seeds; crosses, mean ± s.e.m. Networks trained on the two curriculums move in opposite directions because E1 is a different strategy on each (b): the drive to the port-staying expert is higher in Summer and Fall than in Spring and Winter in both (summer-starting, 13 of 13 seeds). **g**, Change in NM drive around switches into Summer or Fall (solid) and into Spring or Winter (dashed), relative to the three trials before; completion is measured against the last three trials of the new block (trial 0, its first trial). Summer-starting: about one third complete by trial 2 in both directions; by trial 5, two thirds after switches into Summer or Fall and three quarters after switches into Spring or Winter. **h**, Routing: the centered NM, multiplied by the learned filter W and passed through a softmax, gives the weights w_E1_–w_E3_; the policy is Σ_k_ w_k_π_k_, a weighted sum of action probabilities (not logits). Heat maps, the example seeds’ W, row means removed. **i**, Routing weights in 0–20 s by season (left bar, summer-starting; right, winter-starting). Numbers, effective number of experts, N_eff_ = 1/mean(Σ_k_ w_k_^2^). **j**, P(go to port) by season, stacked as each expert’s contribution w_k_π_k_(port) (E1 darkest); black line, the logged policy (reproduced to within 10^−7^).

**Extended Data Figure 5.**
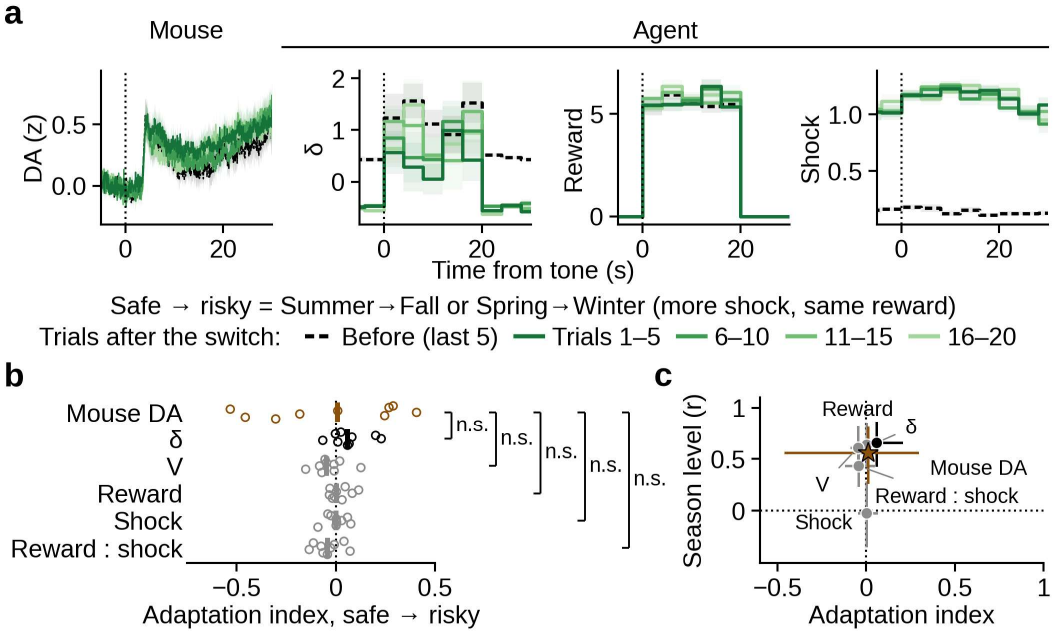
Neither mPFC dopamine nor NeMoE’s prediction error adapts after safe-to-risky switches. Safe-to-risky switches, Summer→Fall or Spring→Winter (more shock, same reward), one per four-season session: 27 switches in 27 sessions of 9 mice; NeMoE, 9 seeds (4 summer-starting, 5 winter-starting). Signals and definitions as in Fig. 3. **a**, Mouse DA and NeMoE’s δ, reward received and shock received around safe-to-risky switches: last 5 trials of the previous block (dashed) and trials 1–5 to 16–20 of the new block; mean ± s.e.m.; dotted line, tone; raw traces. **b**, Adaptation index after safe-to-risky switches, −(E − L)/season range (sign reversed, so positive values mean early trials below the late level, as expected for a worse season). Points, mice or seeds; bars, medians. Mouse DA, +0.01 [−0.46, 0.29]; δ, +0.06 [−0.00, 0.20] (median, 95% bootstrap CI). Each candidate against mice, two-sided exact Mann–Whitney U test, Holm-corrected over five candidates; n.s., not significant (all *P* = 1). **c**, Adaptation index (median) against season level, as in Fig. 3e; error bars, 95% bootstrap CIs.

**Extended Data Figure 6.**
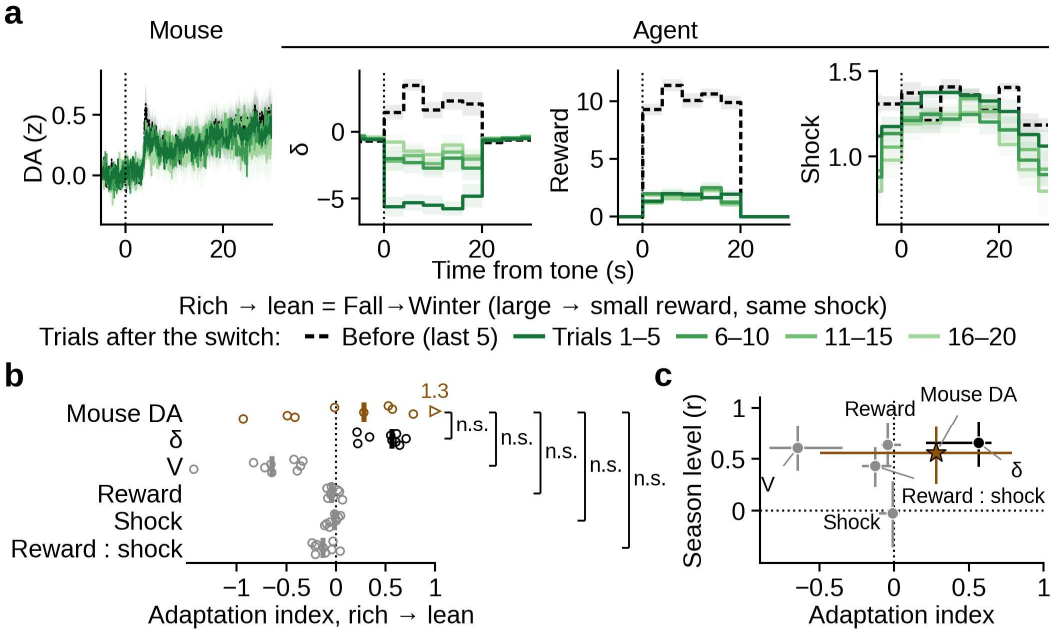
After rich-to-lean switches, NeMoE’s prediction error adapts but mPFC dopamine does not adapt consistently. Rich-to-lean switches, Fall→Winter (less reward, same shock): 14 switches in 27 four-season sessions of 9 mice; NeMoE, 9 seeds (4 summer-starting, 5 winter-starting). Signals, definitions and colors as in Fig. 3. **a**, Mouse DA and NeMoE’s δ, reward received and shock received around rich-to-lean switches: last 5 trials of the previous block (dashed) and trials 1–5 to 16–20 of the new block; mean ± s.e.m.; dotted line, tone; raw traces. **b**, Adaptation index after rich-to-lean switches, −(E − L)/season range (sign reversed, so positive values mean early trials below the late level, as expected for a worse season). Points, mice or seeds; bars, medians; arrowhead, one mouse at 1.3. Mouse DA, +0.28 [−0.49, 0.78]; δ, +0.57 [0.22, 0.64], 9 of 9 seeds above 0 (median, 95% bootstrap CI). Each candidate against mice, two-sided exact Mann–Whitney U test, Holm-corrected over five candidates; n.s., not significant (all *P* ≥ 0.12). **c**, Adaptation index (median) against season level, as in Fig. 3e; error bars, 95% bootstrap CIs.

**Extended Data Figure 7.**
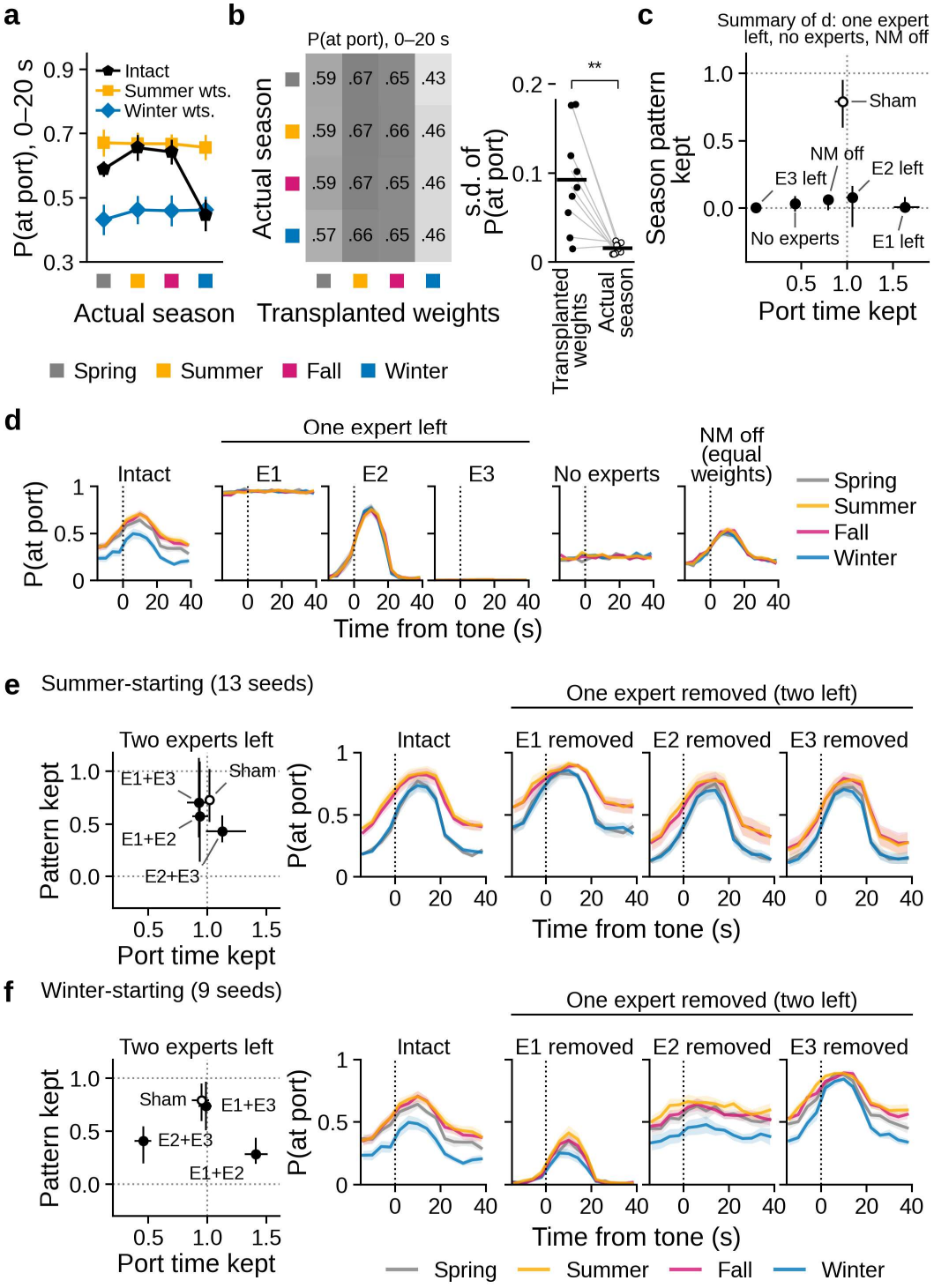
In winter-starting NeMoE, the season pattern also follows the routing weights, and in both curriculums any two experts keep part of it. Acute manipulations of winter-starting NeMoE (9 seeds; the Extended Data Fig. 2 run retrained with weights saved; frozen except NM_1_’s readout, Methods), as in Fig. 4b–e. Mean ± s.e.m. over seeds unless stated. **a**, Weight transplant: P(at port) in 0–20 s by actual season, intact and with Summer or Winter weights (wts.). **b**, Left, every combination of actual season and transplanted weights; numbers, P(at port) in 0–20 s (mean over seeds). Right, per seed, s.d. of P(at port) across transplanted weights and across actual seasons; lines join seeds; bars, means. Behavior follows the weights (8 of 9 seeds; two-sided exact Wilcoxon signed-rank *P* = 0.0078), which carry 0.90 [0.84, 1.07] of the intact season pattern (actual season, −0.02; 95% bootstrap CI). **c**, Summary of **d**: season pattern kept against port time kept for one expert left, no experts and NM off, as in Fig. 4d; error bars, 95% bootstrap CIs; open circle, sham. NM off keeps 0.80 of the port time but 0.06 of the pattern. **d**, P(at port) around the tone by season: intact, one expert left, no experts and NM off (equal weights); dotted line, tone. **e**,**f**, One expert removed (two experts left) in summer-starting (**e**; the Fig. 4 run, 13 seeds) and winter-starting NeMoE (**f**; 9 seeds). Left, season pattern kept ("Pattern kept") against port time kept, as in **c**, for the three two-expert combinations; error bars, 95% bootstrap CIs; open circle, sham. Any two experts keep part of the pattern: summer-starting E2 + E3 0.43 [0.33, 0.59], E1 + E3 0.70 [0.37, 1.13], E1 + E2 0.58 [0.15, 1.09]; winter-starting 0.41 [0.20, 0.55], 0.74 [0.51, 0.97], 0.28 [0.19, 0.44] (sham 0.73 and 0.79), whereas one expert alone keeps at most 0.18 (Fig. 4d) and 0.08 (**c**). Right, P(at port) around the tone by season, intact and with E1, E2 or E3 removed (experts ranked per seed by routing weight, E1 highest); dotted line, tone. The large-reward seasons stay above the small-reward ones with any expert removed (0–20 s, (Summer + Fall)/2 − (Spring + Winter)/2: summer-starting intact +0.13, E1 /E2 / E3 removed +0.08 / +0.11 / +0.09; winter-starting +0.13, +0.06 / +0.10 / +0.06). \**P* < 0.05, \*\**P* < 0.01, \*\*\**P* < 0.001; n.s., not significant.

